# Nucleosome-intrinsic energetics can establish a conserved rate-limiting barrier to nucleosome remodeling

**DOI:** 10.64898/2026.11.30.769319

**Authors:** Robert A. Rodriguez, Alec R. Buttner, Alexander J. Ruthenburg

**Affiliations:** Department of Molecular Genetics and Cell Biology, The University of Chicago, Chicago, Illinois, 60637, United States of America; Department of Biochemistry and Molecular Biology, The University of Chicago, Chicago, Illinois, 60637, United States of America

## Abstract

ATP-dependent nucleosome remodeling activity regulates all DNA-templated processes in the eukaryotic nucleus. Despite recent insight revealing how nucleosome remodelers catalyze sliding through the introduction of DNA deformation at the site of motor domain binding, it remains unclear how these intermediates propagate through the nucleosome. Here, we employ unidirectional remodeling kinetics to investigate the histone- and DNA-level contributions to the remodeling rate by the human NURF complex. Strikingly, we find that the destabilization of dyad-proximal DNA-histone contacts enhances the apparent remodeling kinetics, whereas the ATP consumption rate is independent of dyad stability, with residual ATPase activity at lower, remodeling-refractory temperatures. By altering DNA-histone contact strength on either half of the nucleosome, we demonstrate that remodeling rates hinge on the intervening energetics between the site of remodeler action and the dyad, previously thought to be a negligible contributor to remodeling rate. Our findings extend to the yeast Chd1 remodeler, implying that dyad-proximal DNA-histone energetics constitute a conserved nucleosome-intrinsic rate-limiting barrier to the propagation of remodeling intermediates past the dyad. Thus, intrinsic nucleosome stabilities tracible to underlying sequence may impact remodeling outcomes, which could partially account for apparent nucleosome positioning patterns in cells, some proportion of which have been attributed to sequence alone.

## INTRODUCTION

Eukaryotic chromatin is arranged into several levels of architectural organization, the most elementary of which being the nucleosome comprised of 147 bp of DNA wrapped around an octamer of histone proteins (1–3). Nucleosomes impose constraints on myriad DNA templated processes, ranging from transcription (4–12) to DNA replication (13–16) and repair (17–19). Nucleosomal DNA adopts marked curvature along the histone-facing surface (1, 2), which is proposed to impede the access of some transcription factors (4–6, 20) or DNA damage repair enzymes (17–19) to their target sites. At a larger scale, a stereotyped arrangement of nucleosomes around promoters and replication origins is required for the docking of sterically-demanding transcription and replication machinery (9, 14, 21–23). Attaining the proper chromatin accessibility necessary for these processes is in part driven by the activity of ATP-dependent nucleosome remodelers. Remodelers are large molecular motors which restructure the chromatin landscape through the assembly (24, 25), disassembly (26, 27), repositioning (25, 26, 28), and compositional alteration of nucleosomes (29). Despite specialization amongst four distinct subfamilies of nucleosome remodelers—ISWI, CHD, SWI/SNF, and INO80—the sliding of nucleosomes along DNA is a shared activity (30, 31). Although dynamic nucleosome remodeling is essential to all aspects of nuclear function (32–36), the precise mechanism of this sliding activity and how it may interface with nucleosome variation remains unresolved.

Nucleosomes are structurally and positionally metastable. The radial surface of the histone octamer provides a series of stabilizing minor groove contacts which cumulatively offset the energetic penalties incurred by wrapping DNA on scales below its persistence length (1–3, 37). Despite this, the nucleosome remains mechanically plastic enough to permit enzymatic remodeling. Single-molecule force measurements on nucleosomes suggest that these contacts are not equal in strength (38–41). Rather, contacts near the nucleosome dyad, the center of bound DNA at the nucleosomal pseudo-twofold axis of symmetry, are the strongest and most critical for overall nucleosome stability (38, 39, 42), whereas peripheral contacts are markedly weaker and more prone to spontaneous unwrapping at ambient temperature (42, 43). Notably, post-translational modifications (44–49) or mutations (50–53) found near the dyad destabilize nucleosomes. The earliest known example of this phenomenon is the Switch Independent (Sin) mutants of H3 and H4, which partially compensate for nucleosome remodeling defects in yeast by more facile thermal mobilization of nucleosomes (51–55). Though Sin mutant nucleosomes are more mobile at physiologic temperature due to the local destabilization of integral dyad-proximal contacts which reduce the energetic barrier to thermal mobilization, it remains unclear whether similar disruption of dyad-proximal energetics has functional consequence on remodeler catalyzed nucleosome sliding kinetics.

Alongside histone-level contributions, the mechanical and thermodynamic properties conferred by DNA sequence further add to the complexity of the underlying energetic landscape of the nucleosome. In reconstitution experiments, nucleosomes display an intrinsic sequence preference whereby more flexible and compressible dinucleotide steps are periodically arranged in a manner compatible with the curvature needed for the stable wrapping around the histones (2, 56, 57). This intrinsic sequence preference serves as the thermodynamic basis for standard nucleosome positioning sequences (56, 58–60) and is observed in only a subset of well-positioned nucleosomes *in vivo* (14, 61–64). Rather, the majority of nucleosomes are positioned along a continuum of imperfect stabilities dependent on their sequence composition, and their occupancies likely represent a composite of intrinsic DNA-histone binding energetics and active remodeling processes (64, 65). Early work using the ACF remodeling complex argued that remodelers are largely agnostic to nucleosomal DNA sequence (66). However, these measurements were not unambiguously unidirectional and may therefore be unable to resolve subtle rate differences (67). Conversely, more recent studies have implicated intrinsic sequence flexibilities in biasing the directionality of INO80 and Chd1 remodeling activities (68–74), suggesting that sequence bending energetics may directly regulate nucleosome remodeling activities more broadly. Consequently, it remains largely unexplored whether the underlying nucleosomal DNA sequence energetics can influence nucleosome remodeling rates.

Each productive cycle of nucleosome remodeling requires the sequential disruption and reestablishment of DNA-histone contacts around the circumference of the histone octamer (31, 75–77). During the translocation cycle, a remodeler’s bilobed RecA-like motor module slides the DNA across the histone octamer surface towards the nucleosomal dyad through successive rounds of gripping and releasing DNA coupled to ATP hydrolysis (31, 78). Recent structural and biochemical studies have converged on a model whereupon the two strands of DNA are asynchronously displaced upon motor binding to superhelical location (SHL) 2, culminating in a single base-pair bulge (79–82). Once the distorted remodeling intermediate is formed at SHL2, remodelers are then considered to act as Brownian ratchets to restrict the propagation of this intermediate around the octamer (83–86). Interestingly, there is a spatial separation corresponding to nearly two turns of DNA between remodeler’s site of action at SHL2 where it introduces the bulge (79–82) and the strongest DNA-histone contacts in the nucleosome near the dyad (38–41). Therefore, during remodeling, the defects formed at SHL2 must either propagate over an energy landscape of increasingly strong DNA-histone contacts until ultimately surmounting the dyad, or collapse backwards towards the starting state. This physical distance between the site of initial DNA deformation and the highest energy barrier to DNA translocation in the nucleosome suggests that propagation of remodeling intermediates through this region could be a rate-limiting step. However, whether passage of the intermediates over dyad explicitly limits remodeling rates remains to be explicitly tested.

Here we sought to examine the mechanism of ISWI and CHD subfamily remodeling, specifically testing whether and how protein- and DNA sequence-level alterations to the nucleosome-intrinsic energetic barrier near the dyad could impact remodeling. To explicitly investigate whether the dyad-proximal nucleosomal energetics influences remodeling, we employ strictly unidirectional dual-color nucleosome remodeling assays with the human NURF complex (50, 87–89) and complementary ATP hydrolysis measurements staged across a range of temperatures using nucleosomes bearing the Sin mutant histone H3 T118I (51, 52, 55). Remarkably, we find that reducing the DNA-histone contact strength near the dyad accelerates apparent remodeling kinetics across all temperatures relative to WT nucleosomes without appreciable differences in ATP consumption. This suggests that overcoming the nucleosome intrinsic energetics can be the rate limiting step of nucleosome remodeling. We extend our measurements to nucleosomes where we vary the strength of the DNA-histone contacts on either side of the dyad, revealing differential remodeling kinetics as a function of the local nucleosome intrinsic energy landscape between the site of remodeler action and the dyad. Like the human NURF complex, orthogonal measurements with the distinct *Saccharomyces cerevisiae* Chd1 remodeler display a sharp rate-dependence on dyad-proximal DNA-histone contact strength, suggesting that these nucleosome intrinsic features may constitute a universal barrier to remodeling. This potential rate dependence that we observe with two of the four nucleosome remodeler subfamilies, argues that remodeling efficiencies as a function of different DNA sequences or histone modifications that alter dyad-centered energetics may also contribute to remodeling outcomes that gives rise to the apparent nucleosomal positions found in cells.

## MATERIAL AND METHODS

### Histone Expression and Purification

Sequence validated pRUTH5, a pET30 *Escherichia coli* expression vector derivative, plasmids encoding N-terminally His_6_ tagged human histone genes H2A.a4, H2B.k, and H3.2 C110A and codon optimized His_6_ H4 was expressed from a pET15 expression vector (90) were used for bacterial transformation. The H3.2 C110A T118I Sin mutant is a derivative of H3.2 C110A was constructed via QuikChange mutagenesis (Agilent). In the vector design, the His_6_ tags of H2A, H3 C110A, H3 C110A T118I, and H4 are TEV protease cleavable, leaving no residual scar post-cleavage; whereas the His_6_ tag of H2B leaves behind a single glycine prior to the first native proline of the histone upon R3C cleavage. Each histone construct was transformed in One Shot BL21 Star (DE3) *E. coli* (Invitrogen) alongside pRARE2 (EMD Biosciences) to augment translation of non-codon optimized histone constructs. Single colonies were picked to grow overnight cultures in LB broth supplemented with appropriate antibiotics. These cultures were then used to initiate liter-scale cultures ultimately grown to OD_600_ ∼0.6-0.8 at 37°C and induced at the same temperature upon the addition of 0.6 mM isopropyl-beta-D-thiogalactoside (IPTG; GoldBio). After 4 hours, each liter of culture was harvested by centrifugation and resuspended in 5 mL WL buffer (50 mM sodium phosphate pH 8.0, 100 mM NaCl, 5 mM imidazole, 1 mM phenylmethylsulfonyl fluoride (PMSF; GoldBio), 10 mM 2-mercaptoethanol). The quality of histone induction was assessed via 12% SDS-PAGE.

The following steps are identical regardless of the histone to be purified from liter-scale pellets and are done essentially as described previously (90–92). Histone pellets were thawed and diluted in an additional 35mL WL buffer and subjected lysis by passing the cell suspension through an Avestin EmulsiFlex for ∼6 minutes/liter set at an apical pressure of 15,000psi. Crude, insoluble inclusion bodies were then separated from the soluble lysate via centrifugation (18,000 x g, 15’, 4°C). Inclusion bodies were then homogenized by vigorous vortexing and brief sonication in the presence of ∼1 ml 4mm glass beads (Fisher Scientific) and 5 mL WL buffer, then cleansed with 15 mL WL buffer and 15 mL WL buffer supplemented with 2% Triton X-100. This resuspension was again centrifuged to obtain a cleaner inclusion body pellet (13,000 x g, 10’, 4°C). The glass beads were retained throughout the processing of inclusion bodies to facilitate resuspension of the pellet. The inclusion body pellet was then rinsed once with WL buffer lacking Triton X-100 to cleanse the pellet of residual detergent, resuspended via vigorous vortexing and brief bath sonication in the presence of 5 mL WL buffer, diluted with 35 mL WL buffer, then centrifuged again (13,000 x g, 10’, 4°C) prior to the final resuspension of the inclusion body in ∼4 mL WL buffer to aliquot and flash freeze.

Histone inclusion bodies are then resuspended into a smooth paste in 1 mL dimethylsulfoxide (DMSO). Once homogenized, the resuspension was then solubilized in 25 mL D500 buffer (6.3 M Guanidine•HCl (Thermo Fisher), 500 mM NaCl, 50 mM Tris•HCl pH 8.0, and 10 mM 2-mercaptoethanol (Sigma)) via rotation for ∼1 hr. The mixture was then centrifuged (30,000 x g, 20’, 4°C), and the solubilized, denatured histone was incubated in a glass chromatography column (Bio-Rad) with 2 mL Ni-NTA (QIAGEN) slurry per ∼20 mg protein for at minimum 30 minutes at room temperature. The column was then drained, and the flowthrough was slowly reapplied once to minimize disruption of resin bed while maximizing protein capture. After washing the resin three times, once with 30 mL D500 buffer and twice with 17.5 mL D1000 buffer (6.3 M Guanidine•HCl, 1 M NaCl, 50 mM Tris•HCl pH 8.0, and 10 mM 2-mercaptoethanol), the histones were eluted dropwise with D1000 buffer supplemented with 300 mM imidazole (Thermo Fisher). Purified histone protein was then subjected to dialysis against a histone lyophilization buffer (0.3% (v/v) glacial acetic acid and 10 mM 2-mercaptoethanol) in 3,500 MWCO SnakeSkin dialysis tubing (Thermo Fisher) with three buffer changes prior to preparation quality assessment by 12% SDS-PAGE and lyophilization.

### Histone Octamer Reconstitution

Histone octamers were prepared similarly as to previously described (90–92). Briefly, lyophilized histones were fully dissolved in D0 buffer (6.3 M Guanidine-HCl, 50 mM Tris•HCl pH 8.0, 10 mM 2-mercaptoethanol, and 4 mM ethylenediaminetetraacetic acid (EDTA)) via pipetting and brief rotation. The concentration of each individual histone suspension was then quantified in triplicate by NanoDrop 1000 (Thermo Fisher) using predicted molecular extinction coefficients obtained from ProtParam (https://web.expasy.org/protparam/), and each histone was mixed in near-stoichiometric quantities in D0 buffer (H2A and H2B are added in 1.1 molar equivalents per 1 molar equivalent of H3 and H4 to minimize the formation of sub-octamer complexes). This mixture was then dialyzed against an octamer refolding buffer (50 mM Tris•HCl pH 8, 2 M NaCl, 1 mM EDTA, 5 mM 2-mercaptoethanol) over the span of about 48 hours in a 10kDa MWCO SnakeSkin dialysis tubing (Thermo Fisher). After the first day of dialysis, the mixture was transferred to fresh octamer refolding buffer and 1/50 mass equivalents of TEV and R3C proteases were added to cleave off the N-terminal His_6_ tags. Protease cleavage of the His_6_ tags was assessed by 17% SDS PAGE. After one more fresh octamer refolding buffer exchange, the resulting crude octamer mixture is then briefly concentrated in an Amicon Ultra centrifugal concentrator (10kDa MWCO; Millipore) to a volume of approximately 100 µL, filtered using Durapore PVDF 0.22 µm centrifugal filters (Millipore), and applied directly onto a Superdex 200 10/300 GL increase (GE Healthcare) equilibrated in octamer refolding buffer. Peak fractions of octamer determined by 17% SDS PAGE were then pooled, concentrated, quantified by NanoDrop, and ultimately diluted to a concentration of ∼5-10 μM in octamer storage buffer (10 mM Na•cacodylate pH 7.5, 2 M NaCl, 50% glycerol, 1 mM EDTA, 1 mM dithiothreitol (DTT), 200 µM PMSF, and 1X RL protease inhibitor cocktail [1 mM PMSF, 1 mM ABESF, 0.8 mM aprotinin, 20 mM leupeptin, 15 mM pepstatin A, 40 mM bestatin, 15 mM E-64]).

### DNA Fragment Preparation and Nucleosome Reconstitution

Fluorescently labelled 194 bp DNA fragments containing the 147 bp Widom 601 positioning sequence (56) with 47 bp of linker DNA were generated via Hot-Start PCR amplification almost identically to that described previously with minor adjustments (89). 5’-Cy3- or 5’-Cy5-ACAGGATGTATATATCTGACACGT-3’ and 5’-TCACACCGAGTTCATCCCTTATGT-3’ primers (IDT) were used to amplify a 194 bp DNA fragment from a derivative pGEM-3Z-601 plasmid template designed such that the 601 sequence abuts the fluorescent label at the end of the fragment (Supplemental Table 1). Notably, our derivative pGEM-3Z-601 used for this study has an ablated PspPI restriction enzyme site via single bp mutation located 17 bp away from the end of 601 into the linker DNA. The amplified product was then gel extracted, ethanol precipitated and resuspended in 1x TE buffer (10 mM Tris•HCl pH 8, 1 mM EDTA) before being used as a template for a second, large-scale preparation of the labeled DNA fragment. This product was then cleaned up using a DNA Clean and Concentrator kit (Zymo Research), flash frozen, and lyophilized overnight, then dissolved into 1x TE buffer to a concentration of **≥** 5 μM measured by A_260_ using the spectroscopically determined extinction coefficient of 601 (ε_260nm_ = 2,424,836.6 M^-1^cm^-1^ in 1 x TE). All steps were performed with minimal exposure to ambient light to prevent fluorophore photobleaching. The 601-[Tet-Flip] fragment was generated identically to our 601 fragment described above but with a starting template (synthesized by IDT) wherein the central 73 bp of 601 were flipped relative to the dyad (Supplemental Table 1) (40). Fluorescently labeled 174 bp DNA fragments were prepared exactly as the 194 bp fragments but with an unlabeled 5’-ATGTGATGGACCCTATACGCG-3’ primer to shorten the available linker DNA by 20 bp.

Fluorescently labelled, homogeneously end-positioned nucleosomes were reconstituted by salt gradient dialysis in a manner similar to that previously described with minor adjustments (90). All the below steps were completed in under minimal exposure to ambient light to preserve fluorophore integrity. In brief, nucleosomes were reconstituted in dialysis buttons (Hampton Research) against a salt gradient starting at 200 mL 2M NaCl (from the octamer refolding buffer) that was gradually diluted with 2 L of salt free dialysis buffer (10 mM Tris•HCl pH 8.0, 1 mM EDTA, and 10 mM 2-mercaptoethanol) at ≤ 1mL/minute via peristaltic pump at 4°C overnight. Following completion of the dialysis gradient, nucleosomes were recovered from the dialysis buttons and diluted 1:1 in a nucleosome storage buffer (10 mM Na•cacodylate pH 7.5, 20% glycerol, 1 mM EDTA, 1x RL protease inhibitor cocktail) and used within two weeks of reconstitution. Reconstitution quality was evaluated by 7% acrylamide 0.5x TBE native PAGE, and the ratio of nucleosome to free DNA was measured by densitometry (ImageQuant TL; GE Healthcare). Importantly, octamer was titrated empirically to minimize the total proportion of free DNA in the reaction mixture upon recovery such that free DNA comprises no more than ∼10% of the mixture. Nucleosome concentration was determined by triplicate A_260_ measurements using the DNA extinction coefficient.

### Production of Recombinant Baculovirus and Expression of Intact NURF Complex

Recombinant human NURF complex was expressed as described previously for the *Drosophila melanogaster* complex (87, 89, 93). N-terminal His_6_ and C-terminal FLAG doubly tagged BPTF in pFastBac as well as untagged SNF2L and RbBP4 constructs encoded pFastBac dual plasmids (Invitrogen), respectively were transformed into DH10Bac chemically competent *E. coli* (Invitrogen) for recombination into bacmid vectors. After four hours of shaking incubation at 37°C, transformants were plated onto bacmid blue-white selection plates (LB agar plates supplemented with 50 μg/mL kanamycin, 7 μg/mL gentamycin, 10 μg/mL tetracycline, 40 μg/mL IPTG, and 100 μg/mL BluoGal) and incubated in the dark for several days at room temperature. Single white colonies were then picked to inoculate overnight liquid cultures incubated at 37°C overnight prior to bacmid isolation via alkaline lysis. In short, overnight liquid culture is pelleted and resuspended in 300 μL of pre-lysis resuspension buffer (15 mM Tris•HCl pH 8.0, 10mM EDTA, 100 μg/mL RNase A), then are lysed with 300 μL alkaline lysis solution (0.2 M NaOH and 1% SDS [w/v]) with gentle inversion and brief incubation at room temperature. Following lysis, 300 μL of 3 M potassium acetate pH 5.5 is slowly added to the lysate and mixed by gentle inversion, and the resultant mixture is incubated on ice for 10 minutes before centrifugation (14,000 x g, 10’, 4°C) to pellet the precipitate. The supernatant is then mixed with 800 μL of pure isopropanol in a fresh tube, incubated on ice for 10 minutes, then centrifuged (14,000 x g, 15’, 4°C) to pellet crude bacmid. The bacmid pellet is then washed with 500 μL of 70% ethanol, gently inverted, centrifuged (14,000 x g, 5’, 4°C) and dried at room temperature prior to resuspension in 1x TE. Recombinant bacmid products were validated via PCR amplification to ensure that each insert was oriented correctly during recombination. In short, pUC/M13 forward (5’-CCCAGTCACGACGTTGTAAAACG-3’) and reverse (5’-AGCGGATAACAATTTCACACAGG-3’) primers together validate the length of the insert, while pUC/M13 forward or reverse primers paired with insert specific primers validate the orientation of the insert.

*Spodoptera frugiperda* Sf9 insect cells (Gibco) were maintained at 27°C in Sf-900 III SFM media (Gibco) supplemented with 10% fetal bovine serum (FBS; Avantor), 1x penicillin/streptomycin (Gibco), and 1x gentamycin (Gibco) in a Kühner ISF-4-W shaker incubator. Sf9 stock cultures underwent daily media changes and were routinely split when a density of 2 x 10^6 –^ 4 x 10^6^ cells/ mL was achieved. Transfection of recombinant bacmid constructs and amplification of baculoviral stocks in deep well block format (Qiagen) were carried out as outlined in established protocol (94). For transfection of the recombinant bacmid into Sf9s, cells at a viability of >95% were seeded into deep well blocks at a density of 1.8 x 10^6^ cells total in 2 mL per reaction, sealed with AirPore tape (Qiagen), and incubated (27°C, 180rpm) for an hour. 2 μg recombinant bacmid and 8 μL FuGene HD Transfection Reagent (Promega) were diluted independently in un-supplemented Sf-900 III SFM media, mixed, and incubated together at room temperature for an hour. Concurrently, Sf9 cells were gently pelleted by centrifugation (200 x g, 5’), washed with un-supplemented Sf-900 III SFM media and pelleted again before resuspension in 800 μL Sf-900 III SFM media. Resuspended cells were returned to fresh wells, and the FuGene HD:bacmid complex mixture was then added dropwise to each cell suspension and left to incubate (27°C, 180 rpm) for a minimum of three hours. After three hours, the cells were then diluted with 2 mL supplemented Sf-900 III SFM media and incubated (27°C, 180rpm) for 5 days. The transfected cells are then counted and pelleted, and the resulting baculovirus-containing supernatant is then filtered through sterile 0.22 μm PES syringe filters (Foxx Life Sciences) and stored at 4°C, protected from light. The remaining cell pellets are then lysed in 1x PBS (Gibco), 1x RL PI cocktail, ∼ 100 mM 2-mercaptoethanol, and LDS loading buffer to a working concentration of 1x and boiled for 10’ before runni ng the lysates are on NuPAGE Tris-Acetate 3-8% gels (Invitrogen) to check for expression.

All recombinant baculovirus was then amplified no more than twice in the following manner to increase titer. Baculovirus stock at a multiplicity of infection (MOI) below 1 (i.e., cell death/senescence < cell proliferation) is added to 2×10^6^ Sf9 cells seeded in a deep well block, covered with AirPore tape, and left to incubate for one hour at room temperature. The cells are then diluted with supplemented Sf-900 III SFM media to a density of approximately 1×10^6^ cells/mL and incubated (27°C, 180rpm) for 72 hours total, inspecting the cell count, viability, and morphology at 48- and 72-hours post-transduction. After 72 hours, amplified baculovirus and the remaining cell pellet will be harvested identically to that described above.

After two rounds of amplification of both BPTF and SNF2L/RbBP4 baculoviral stocks, test co-transductions were conducted to optimize the expression of the full NURF complex in Sf9s. All transductions are conducted essentially identically to the procedure described above, with the only differences being the transduction with both viruses simultaneously, a desired MOI of each virus at ≥ 1 (*i.e.*, cell death ≥ cell proliferation), and a check of cell count, viability, and morphology at 24 hours post-transduction in addition to 48 and 72 hours (87). BPTF virus is chosen to be stoichiometrically limiting relative to SNF2L and RbBP4 to minimize the presence of its degradation products in downstream procedures. Once an optimal amount of each virus and time to permit robust co-expression has been identified, proportionately upscaled co-transductions were conducted on liter-scale Sf9 cultures in 2.8L Fernbach flasks (Thermo Fisher) shaken at 120rpm. After the transduction period, liter cultures were pelleted (800 x g, 15’, 4°C) and flash frozen.

### Purification of the Human NURF Complex

Reconstituted human NURF complex was purified from Sf9 cells essentially as described for the *Drosophila melanogaster* complex (87, 93) with slight alterations described below. All buffers used in the steps below are supplementations to a basis buffer referred to as Na-HEGN0 Basis Buffer (25 mM HEPES•KOH pH 7.6, 1 mM EDTA, 10% (v/v) glycerol, and 0.02% (v/v) NP-40; the number following “HEGN” describes the concentration in mM of NaCl supplementing the buffer) and are chilled to 4°C before using. In brief, liter-scale Sf9 cell pellets validated to express each NURF subunit are resuspended in 20 mL HEGN400 (basis buffer supplemented with 400 mM NaCl, 1 mM 2-mercaptoethanol, and 2x RL protease inhibitor cocktail) and Dounce homogenized (Wheaton) with 20 strokes on ice. The resultant homogenate is clarified (15,000 x g, 30’, 4°C) and diluted two-fold in HEGN0 supplemented with 2x RL protease inhibitor cocktail to dilute the NaCl concentration by half. 2 mL anti-FLAG M2 Affinity Gel (Millipore Sigma) slurry is then added to the homogenate and nutated at 4°C for no longer than an hour to capture fully assembled NURF via the BPTF subunit. The mixture is then transferred to a glass Econo-Column chromatography column (Bio-Rad), drained, carefully reapplied once without disturbing the resin bed, and then washed 3x with 10mL HEGN400 supplemented with 1 mM DTT and once with 10 mL HEGN100 (100 mM NaCl, supplemented with 3 mM MgCl_2_, 1 mM DTT, 2x RL protease inhibitor cocktail). The resin is then transferred to an Eppendorf tube, incubated with HEGN100 supplemented with 800 μg/mL 3xFLAG peptide (Tufts Peptide Synthesis Core), nutated for 10-15 minutes at 4°C, and gently spun (200 x g, 3’, 4°C) to isolate the eluted protein in the supernatant. The elution step is repeated twice. Prior to aliquoting and flash freezing, the NURF elutions are quantified via band densitometry versus a bovine serum albumin (BSA; Pierce) standard titration series on a NuPAGE Tris-Acetate 3-8% gel (Invitrogen) stained with Sypro Ruby (Invitrogen), measuring the SNF2L concentration relative to the BSA standard (Pierce) series (Supplemental Fig. 1A).

### Expression and Purification of Recombinant Yeast Chd1

The plasmid pDEST17-scChd1(118–1274) encoding N-terminally His_6_ tagged *Saccharomyces cerevisiae* Chd1 a.a. 118-1274 (a gift from I. Nodelman and G. Bowman) was co-transformed in One Shot BL21 Star (DE3) *E. coli* alongside pRARE2 (EMD) and purified according to previous protocol (95). Briefly, 10 mL of overnight culture was added per liter of culture and incubated at 37°C until an OD_600_ ∼0.5, chilled down to 18°C, then induced with IPTG at 0.5 mM and grown for an additional 18 hours. Cells were then harvested by centrifugation and resuspended in Chd1 buffer A (50 mM Tris•HCl pH 7.5, 500 mM NaCl, 10 mM imidazole, 10% glycerol, 1 mM PMSF, 1x RL protease inhibitor cocktail, and 1 mM DTT) before flash freezing for storage at −80°C. Thawed cell pellets were mechanically lysed in Chd1 buffer A via Avestin EmulsiFlex at 15,000psi for 6 minutes/liter, and the resulting lysate was clarified by centrifugation (45,000 x g, 20’, 4°C). Once clarified, the lysate was then incubated in-column with 2 mL of Ni-NTA agarose slurry (Qiagen) for 30 minutes at 4°C before draining the column and reapplying the flowthrough to the resin once. Resin was washed 3 times with 15 mL Chd1 buffer A before elution with Chd1 buffer A supplemented with 400 mM imidazole. The resultant elution was then diluted fivefold in Chd1 buffer B (50 mM Tris pH 7.5, 10% glycerol, 1 mM PMSF, 1x RL protease inhibitor cocktail) before its application to a 5 mL SP-HP HiTrap ion exchange column pre-equilibrated with Chd1 buffer C (50 mM Tris•HCl pH 7.5, 100 mM NaCl, 10% glycerol). After column washing with Chd1 buffer C, bound Chd1 was eluted via a linear gradient to 50% Chd1 buffer D (50 mM Tris•HCl pH 7.5, 1 M NaCl, 10% glycerol). Fractions containing Chd1 were then incubated overnight with Prescission protease (∼1/50 mass equivalents) at 4°C to cleave off the N-terminal His_6_ tag. Once cleaved, the resultant protein was then concentrated using 30kDa Amicon centrifugal concentrators (Millipore) and purified on a Superdex 200 Increase 10/300 GL size exclusion column (GE Healthcare) pre-equilibrated with Chd1 buffer E (50 mM Tris•HCl pH 7.5, 300 mM NaCl, 10% glycerol, 1 mM PMSF, and 1 mM DTT) to separate Chd1 from the tag. Peak fractions were analyzed on 10% SDS-PAGE gels, pooled, concentrated, and stored at −80°C (Supplementary Fig. 1B). Chd1 concentration was obtained via densitometric comparison against a BSA standard curve on 10% SDS-PAGE gels stained with Sypro Ruby (Invitrogen) (Supplementary Fig. 1C).

### Unidirectional Dual-Color Nucleosome Remodeling Assays

Nucleosome remodeling assays at each temperature assayed were performed under conditions similar to that as outlined previously for NURF (87–89) and Chd1 (86, 95); however, each were adjusted such that the remodeling of two differently labelled nucleosomes could be measured simultaneously (96, 97). This format permits direct comparison of the remodeling of both two types of nucleosomes within a single replicate, this minimizing confounding variation between comparisons. For NURF, molar equivalents of each nucleosome (150 fmol each) were incubated with 1150 fmol NURF in a 10μL reaction volume containing 1x NURF sliding buffer (20 mM Tris•HCl pH 7.6, 20 mM KCl, 3 mM MgSO_4_, and 4% glycerol), 50 mM NaCl, 2 mM PMSF, and 2 mM 2-mercaptoethanol. For Chd1, identical concentrations of each nucleosome to those above were incubated with 10 nM Chd1 in a 10 μL reaction volume containing 1x Chd1 sliding buffer (20 mM HEPES•KOH pH 7.6, 50 mM KCl, 5 mM MgCl_2_, 0.1 mg/ml recombinant albumin (NEB), 1 mM DTT, and 5% sucrose). After thermal pre-equilibration in a Digital Chilling/Heating Dry Bath (Torrey Pines Scientific) to an externally calibrated digital thermocouple thermometer (Fluke), ATP (Thermo Fisher) at a final concentration of 10 mM was the last component added to each remodeling reaction to initiate the time course. At each time interval following the addition of ATP (10 seconds, 2 minutes, 4 minutes, 8 minutes, 16 minutes, 32 minutes, and 64 minutes), 1.25 μL of the nucleosome remodeling reaction was quenched in 3.75 µL of ice-cold quenching buffer. For reactions using NURF, the quenching buffer was comprised of 1x NURF stop buffer (40 ng/mL poly dA:dT, 5 mM EDTA, and 6% (w/v) sucrose) freshly supplemented with ATPγS (Jena Biosciences) to a final concentration of 10 mM once the reaction has been added. Chd1 nucleosome remodeling reactions, done at the same volume scale, were quenched in 3.75 µL 1x Chd1 stop buffer (20 mM HEPES pH 7.6, 50 mM KCl, 0.1 mg/ml recombinant albumin (NEB), 1 mM DTT, 5% (w/v) sucrose, 5 mM EDTA, and 150 ng/μL salmon sperm DNA (Invitrogen)). All reaction quenches were shielded from ambient light on ice until the time course has been completed. 2.5 μL of each quenched time point was resolved by large-format (18 x 16 cm) 0.2x TBE 5% 37.5:1 acrylamide:bis-acrylamide native PAGE for 200 minutes at 300 V in a SE600 Standard Chroma Vertical Electrophoresis System (Hoefer) held at a constant 4°C via recirculating chiller pump (VWR). Notably, the acrylamide mixture was degassed using SteriFlip filters (Millipore) for >30 minutes prior to polymerization, poured into 18 x 16 cm low fluorescence glass plates (GE Healthcare), and pre-ran at 400V for two hours. Gels were scanned in-plate via Amersham Typhoon (GE Healthcare) using both Cy3 and Cy5 channels. To each scan, nucleosomal band signal was quantified by densitometry after rolling ball background subtraction using ImageQuant TL (GE Healthcare). The percent of remodeled species (i.e., N2 and N3 positional isomers relative to starting N1, and free DNA when necessary) is calculated from the densitometry signal output as follows:

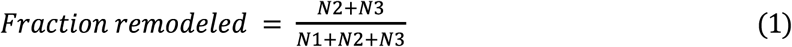

The percent of each individual positional isomer is calculated similarly, for instance N3 accumulation over time is obtained from:

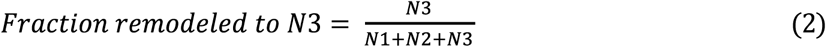

To describe the pseudo-first order kinetics of remodeling under our conditions and to obtain observed rate constants, *k_obs, sliding_,* time course data are fit to a one phase association exponential model in Prism 10 (GraphPad):

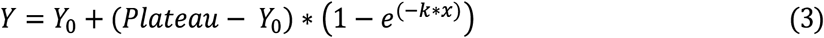

Where Y_0_ represents the fraction remodeled at the start of the reaction, x represents time, Plateau represents the horizontal asymptotic value for Y as time approaches infinity, and k represents the observed rate constant. For all measurements, the Y_0_ parameter is constrained to equal 0 to account for previous background subtraction during our densitometric analysis, and the Plateau was allowed to float with an upper bound constraint of Plateau ≤ 1.0 to preclude extrapolation of slower reactions which failed to reach apparent completion during the allotted timeframe to a physically impossible value.

### Thermal Mobilization Assays

Thermal mobilization assays were carried out similarly to the previously described nucleosome remodeling assays using NURF, but in the absence of enzyme and ATP. These assays were conducted across a broader timeframe (30 minutes, 1 hour, and 2 hours) and at a higher temperature regime (30°C, 42.5°C, and 50°C). Timepoints were quenched and resolved identically to remodeling assays.

### ATPase Assays

The nucleosome-stimulated ATPase activity of NURF was assessed via thin-layer chromatography (TLC) (87, 98) In brief, assays were staged in similar buffering systems to that of the dual-color nucleosome remodeling assays, but with each nucleosome type queried independently; however, the amount of nucleosome and NURF added was adjusted such that the concentration of nucleosome was above the empirically measured Michaelis constant, *K_M_*, at a fixed concentration of NURF and an excess of total ATP in the reaction. The reactions were comprised of 1x NURF remodeling buffer, 50 mM NaCl, 2 mM PMSF, and 2 mM 2-mercaptoethanol, 300 fmol NURF and either 500 fmol WT or Sin H3 T118I nucleosomes in a volume of 8.5μL prior to ATP addition. 1.5 μL of a 2:1 mixture composed of 300 μM unlabeled ATP (Thermo Fisher) and [γ-^32^P] ATP (Revvity; 3000 Ci/mmol, 10 mCi/mL) solution is then added to each reaction to begin the time course. NURF and ATP only conditions serve as controls for nucleosome stimulation and background ATP hydrolysis, respectively. At each time point collected, 0.5 μL the reaction is dotted onto 20 x 20cm POLYGRAM cellulose TLC plates impregnated with polyethyleneimine (Macherey-Nagel), quenching the reaction. The plate is then placed inside a TLC chamber containing a 0.5 M LiCl and 1 M formic acid mobile phase solvent for 75 minutes (or until the solvent front has reached 1-1.5 cm the top of the TLC plate), dried for an hour, and used to expose a BAS-IP MS 2025 storage phosphor screen (FujiFilm) for 90 minutes. Phosphor screens were then imaged using an Amersham Typhoon (Cytiva). Ratiometric analyses of released inorganic phosphate (P_i_) and non-hydrolyzed ATP were performed analogously to that of our dual-color nucleosome sliding assays with adjustments to the rolling ball radius to fully integrate the area under the non-hydrolyzed ATP curve. Background subtracted P_i_ release during our measurements is as follows:

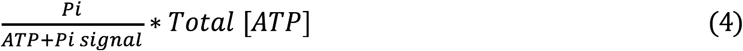

The data is then subject to linear regression in Prism 10 (GraphPad) with an X-intercept constrained to pass through the origin to identify the slope of the line as a measure of the observed initial rate constant of ATP hydrolysis per replicate. Time points were empirically determined for higher and lower temperatures to ensure proper capture of initial rate of hydrolysis, constraining the analysis to less than 10% reaction completion and prior to any apparent flattening of the slope.

### Computational Estimation the Intrinsic Flexibility of DNA Sequences via DNAcycP2

The intrinsic flexibility of our 601 and 601-[Tet-Flip] sequences was estimated via predicted DNA cyclization scores (C-scores) obtained using the online deep-learning tool DNAcycP2 trained on a loop-seq dataset from *Saccharomyces cerevisiae* genomic DNA (99, 100).

### Computational Estimation of Nucleosome Energetics

The energetic landscape of different nucleosome positioning sequences were predicted utilizing a DNA sequence-based periodic probabilistic model derived previously (101). In short, the model relies on a probability function defined by the expected periodic distribution of TA, TT, AA, and GC dinucleotides within a sequence and is parameterized by the period (p), length (N), and probability amplitude (B). Published parameter values were used (101): p = 10 bp, N = 74, and probability amplitude B = 0.2. Length specifically defines a 74 bp DNA binding window representing the (H3-H4)_2_ footprint which is slid across the input sequence at single bp increments to evaluate the sequence against the dinucleotide step probabilities within the window. Given the input sequence, the model calculates a likelihood ratio at each position for both strands independently, takes the negative natural logarithm of each ratio, and uses the weighted-averages to report a dimensionless sequence-dependent free energy (ΔG/k_B_T) per position. In addition to 601 and 601-[Tet-Flip] sequences used experimentally within this study, these predictions were extended to the MMTV 3’ LTR positioning sequence (60) energetic landscape as a representation of a weaker sequence.

### Structural Visualization

Structures for WT (PDB 1AOI) (1) and Sin H3 T118I (PDB 1P3M) (52) were visualized and superimposed using UCSF ChimeraX (102, 103). Structures were superimposed via the Matchmaker command wherein each histone chain was paired with its equivalent counterpart in the opposing structure. To calculate per residue Cα root mean squared displacements (RMSDs), equivalent chains within the superposition (e.g., H3 chain A from both structures) were sequence aligned with one another via the command sequence associate. Once associated, per residue Cα RMSDs for the aligned chains were extracted via the chain sequence header.

## RESULTS

### A unidirectional competitive nucleosome remodeling assay sensitive enough to measure subtle NURF remodeling rate differences

Early biochemical characterization of NURF’s remodeling activity revealed that it slides mononucleosomes situated at the extreme end of a DNA fragment towards the fragment’s center (89), a common feature of ISWI subfamily remodeling enzymes (104, 105). To measure the simultaneous remodeling rates of two compositionally distinct nucleosomes, we adapted a previously established dual-color remodeling approach using end-positioned nucleosomes distinguishable by orthogonal fluorophores (50) to the 194 bp fragment (601–194) used to biochemically characterize the remodeling activity of the *Drosophila melanogaster* NURF complex (89) (Fig. 1A). Equimolar concentrations of Cy3- and Cy5-labeled nucleosomes are mixed within the same remodeling reactions with purified recombinant human NURF (Fig. 1, Supplemental Fig. 1A), then quenched over time to quantify remodeling by native gel shift (89). Critically, this dual-color system (50) enables concurrent measurement of discrete nucleosome substrates being competitively remodeled with the same source aliquot of NURF, circumventing batch effects within a given experimental replicate.

**Figure 1:**
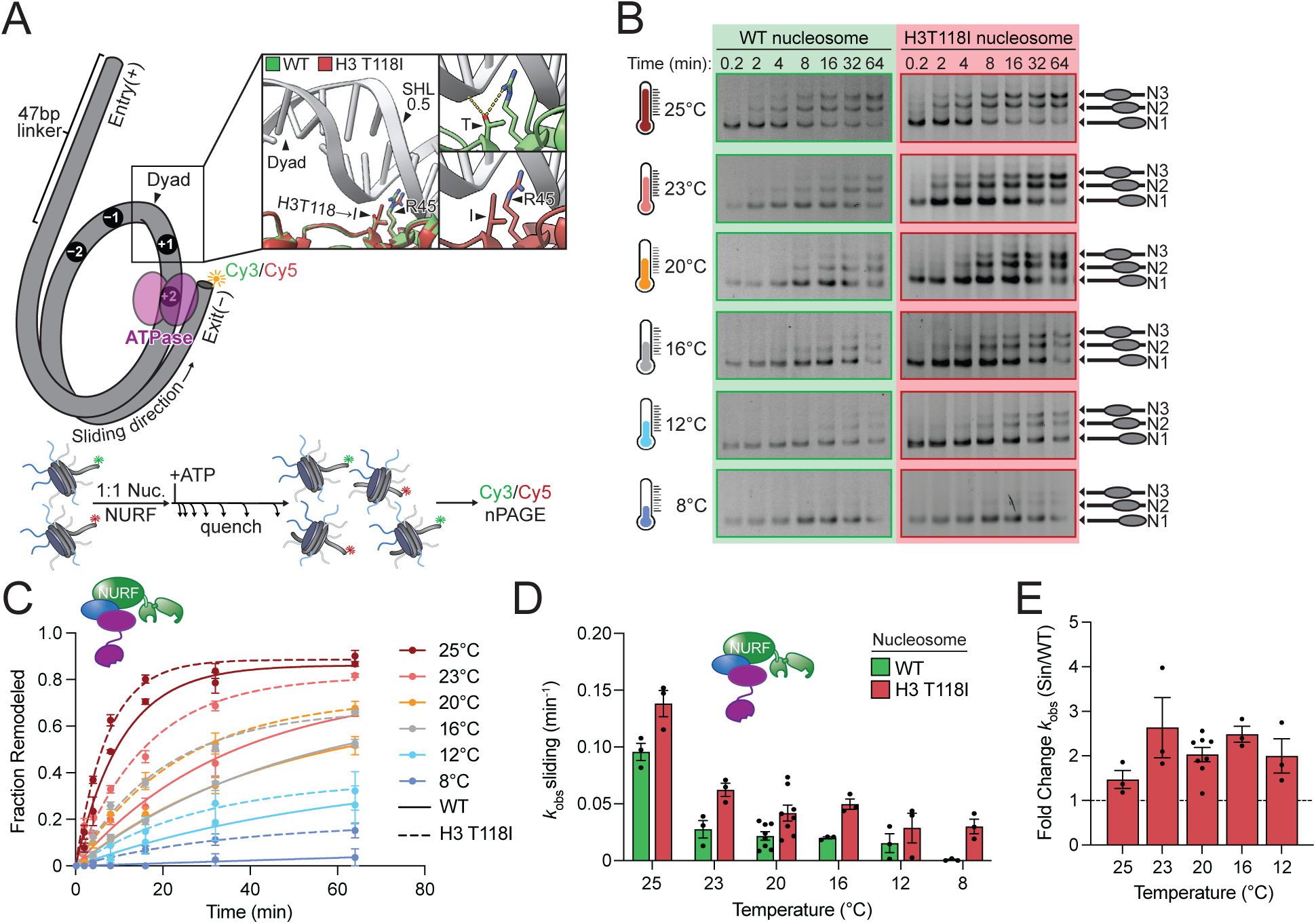
Reducing dyad-proximal DNA-histone contact energetics via Sin mutation enhances the remodeling rate of NURF. (A) Substrate design and location of H3 T118I Sin mutant (51, 52) adjacent the dyad. (Upper left) A cartoon depicting the superhelical arrangement of fluorescently labeled 601-194 DNA fragments used to reconstitute end-positioned nucleosomes remodeled in the following experiments. The ATPase motor module in the SNF2L subunit of NURF, depicted here as two purple RecA-like lobes, docks on the nucleosome at superhelical location +2 (SHL+2, different SHL positions in the DNA are indicated by black circles). ATPase docking on SHL-2 is possible but would not result in productive remodeling. Nucleosomal DNA is labeled with either a Cy3 or Cy5 fluorophore on the exit DNA side. In addition to the core 601 positioning sequence (56), these DNA fragments have an additional 47 bp linker DNA (89). (Upper right) The superposition of WT (1AOI; green) (1) and H3 T118I (1P3M; red) (52) nucleosomal structures focusing on the binding motif at SHL±0.5. Flanking this inset on the right is a further expanded view of each structure depicting the H3T118-H4R45 DNA interface with dashed gold lines depicting hydrogen bonds. The top and bottom views illustrate the canonical and H3 T118I interface, respectively. (Bottom) A schematic depicting the dual-color remodeling assay used previously (50) but adapted to the 601-194 substrate with hydroxy-radical mapped remodeled positions for NURF (89). (B) Representative native gels depicting the remodeling of WT (green; Cy3) and H3 T118I (red; Cy5) nucleosomes over time across a range of temperatures by NURF (Supplemental Fig. 1A). Nucleosomes begin as end positioned (N1) and are slid towards more central (N2 and N3) positions over time. (C) Quantification of the averaged fraction of nucleosomes remodeled by NURF as a function of time across temperatures in at least three independent experiments. Fraction remodeled is defined by the sum of the signal density for N2 and N3 positions divided by total nucleosomal signal per time point. Data are simultaneously fit to a first order integrated rate law. For clarity, we present average and s.e.m. per condition with the aggregate fit for WT (solid line) or H3 T118I (dashed line). (D) Mean observed rate constants (*k_obs, sliding_*) for the NURF-catalyzed remodeling of WT and H3 T118I nucleosomes across temperature. Each dot depicts an independent replicate (n ≥ 3). Error is reported in s.e.m. (E) Replicate-matched fold change *k_obs, sliding_* (Sin/WT) as a function of temperature. Fold change measurements at 8°C are not included due to the lack of observed remodeling of WT nucleosomes at this temperature across most replicates. Error is reported in s.e.m.

As a proof of principle that the dual-color system is amenable to remodeling by NURF, and to ensure that our kinetics are unambiguously unidirectional, we compared the remodeling of WT nucleosomes reconstituted onto DNA fragments of different lengths (Supplemental Fig. 2). NURF remodels 601-194 nucleosomes in a seemingly unidirectional manner towards distinct translational positions representing local thermodynamic minima, each spaced 10 bp apart as mapped by hydroxyl radical footprinting (89). By gel shift, these positions, referred to as N1, N2, and N3, represent the fast migrating starting position, a partially centered intermediate position, and a slow migrating near-central position, respectively (89). However, it is conceivable that the apparent rates are a composite of translocation towards more central positions and the backtracking from N3 to N2. We reasoned that if the extranucleosomal DNA was designed to accommodate only a single translocation step (601–174) and the apparent rate constant (*k_obs, sliding_*) was equivalent to that of 601-194 nucleosomes, then our measured kinetics could be considered unidirectional with minimal contribution from potential N3 to N2 backtracking. To this end, we measured the concurrent nucleosome remodeling kinetics of nucleosomes reconstituted onto either 601-194 or 601-174 DNA fragments. Consistent with the *Drosophila* complex (89), we find that human NURF also remodels 601-194 nucleosomes away from the N1 position, through N2 and towards N3 (Supplemental Fig. 2A, D; red). Importantly, we find that NURF remodels 601-174 nucleosomes towards only the N2 position (Supplemental Fig. 2A, D), and that the apparent fraction remodeled and *k_obs, sliding_* for the two nucleosomal species is identical within experimental error (Supplemental Fig. 2B, C). Together, these results imply that kinetic measurements using 601-194 nucleosomes represent unidirectional remodeling by NURF.

### Weakening of dyad-proximal DNA-histone contacts increases the NURF-mediated nucleosome remodeling rate

Given the more facile thermal mobilization of nucleosomes reconstituted with Sin-mutant histones in the absence of remodeling enzymes (51–53), we reasoned that these nucleosomes could serve as a tool to explore how DNA-histone contacts contribute to an energetic barrier to NURF catalyzed remodeling. Among the Sin mutations, we chose H3 T118I as it displays the most facile thermal mobilization on weaker DNA positioning sequences (51–53) and is a key component of the DNA-binding site 5 bp away from the nucleosome dyad at SHL±0.5 (1, 52) (Fig, 1A, Supplemental Fig. 3A). H3 T118 plays a multifaceted role within this binding site: the β-hydroxyl group forms hydrogen bonds with both the nearby phosphate backbone and the guanidinium of H4 R45. The latter hydrogen bond constrains the arginine side chain to adopt a particular conformation within the minor groove (1, 3). When substituted with the sterically bulkier isoleucine, both of these interactions are lost and the arginine side chain’s conformational entropy increases (52) (Supplemental Fig. 3A), resulting in the compromised stability of the nucleosome at the dyad. Importantly, the structural consequences of this mutation are restricted to the dyad-proximal SHL±0.5 binding sites (52) (Supplemental Fig. 3B). The other contacts made by the (H3/H4)_2_ tetramer—SHL±1.5 and SHL±2.5—remain unperturbed (52) (Supplemental Fig. 3B), implying that the DNA-histone contact energetics are largely unchanged at SHL±2 where a remodeler’s motor acts. Given this highly localized disruption targeting the strongest DNA-histone contacts near the dyad (38–42), we hypothesized that H3 T118I nucleosomes may be more permissive to the passage of remodeling intermediates past the dyad, and if this step of remodeling was rate-limiting, could manifest in measurable kinetic differences.

Thus, we sought to leverage the dual-color nucleosome remodeling system to directly compare the nucleosome remodeling kinetics of WT and H3 T118I. We reasoned that kinetic measurements as a function of temperature could provide an additional means to interrogate the contributions of dyad-proximal nucleosome energetics to remodeling rate by varying the kinetic energy available to overcome the energetic barrier. Across a broad range of temperatures (25°C - 8°C), we observe a mostly monotonic downward trend in the overall fraction of nucleosomes remodeled (Fig. 1B, C, Supplemental Fig. 4) and the corresponding apparent *k_obs, sliding_* (Fig. 1D) as a function of temperature. Yet to our surprise, across all temperatures assayed, we observe a consistently greater fraction remodeled within our time course and a near two-fold larger *k_obs, sliding_* for H3 T118I nucleosomes as compared to WT nucleosomes (Fig. 1B-E). Qualitatively, this increase in apparent *k_obs, sliding_* for H3 T118I nucleosomes is evident by the earlier appearance of N2 and N3 remodeling products relative to WT nucleosomes (Fig. 1B). Strikingly, NURF can generate an appreciable population of H3 T118I nucleosomes remodeled to the N2 and N3 positions at 8°C whereas WT nucleosomes remain immobile (Fig. 1B-D). To verify that our H3 T118I measurements do not represent a composite of NURF-catalyzed remodeling and thermal mobilization, we employed thermal mobilization assays with H3 T118I nucleosomes at temperatures well beyond those used in our enzymatic assays (30°C - 50°C; Supplemental Fig. 5A). Consistent with the greater thermodynamic stability of nucleosomes reconstituted with 601 as compared to the weaker positioning sequences used in previous Sin thermal mobilization assays (51, 52, 56), we do not observe any thermal mobilization nor increase in free DNA, arguing for negligible enzyme-independent remodeling. To rule out the possibility that the apparent rate differences are a function of differential fluorophore imaging sensitivity, we performed dual-color remodeling assays where the fluorophores were reciprocally swapped on WT and H3 T118I nucleosomes (Supplemental Fig. 5B). Even with this reciprocal labeling, we find that NURF remodels H3 T118I nucleosomes at an approximately two-fold higher rate than WT nucleosomes (Supplemental Fig. 5C). Taken together, these findings suggest that the dyad-proximal DNA-histone contacts contribute to a kinetic barrier which can limit the rate of nucleosome remodeling, and that the weakening of these contacts renders a nucleosome more susceptible to productive nucleosome remodeling by NURF.

### The rate of NURF ATP hydrolysis is insensitive to DNA-histone contact strength near the dyad

Since nucleosome remodeling is an ATP-dependent process (106), it is conceivable that the observed kinetic discrepancy between WT and H3 T118I nucleosomes could be due to differential ATP consumption. This is reminiscent of what has been previously described for the enzymatic activities of ISWI remodelers on H2A.Z-containing nucleosomes, whereby the increased remodeling rate is coupled to increases in ATPase consumption (97). However, unlike H2A.Z nucleosomes, which provide distinct binding interfaces from those of canonical nucleosomes that may further regulate catalytic activities (74, 97, 107), H3 T118I nucleosomes primarily alter the underlying dyad energetics without gross structural change (Supplemental Fig. 3). Thus, an alternative possibility is that ATP hydrolysis is insensitive to the differences in dyad-proximal DNA-histone contact strength between WT and H3 T118I nucleosomes, but a later step of remodeling is sensitive to these differences.

To distinguish these possibilities, we employed thin layer chromatography to assess the initial ATP hydrolysis rates across a similar temperature regime used in our remodeling experiments with WT and H3 T118I nucleosomes (Fig. 2A). We find equivalent ATP hydrolysis rates, within experimental error, irrespective of the dyad-proximal DNA-histone contact strength (Fig. 2B). This contrasts with our remodeling experiments where the apparent *k_obs, sliding_* is consistently larger at all temperatures for H3 T118I nucleosomes. Yet, similar to our nucleosome remodeling kinetic measurements, we find that the overall rate of ATP consumption declines with temperature (Fig. 2B, Supplemental Fig 6). Importantly, the thermal dependence on ATPase activity is distinct from nucleosome remodeling. For instance, NURF’s ATPase activity only slightly declines across temperature before a steep diminution at 12°C (Fig. 2B, Supplemental Fig. 6), whereas the nucleosome remodeling rate appears more monotonic in its decline with temperature (Fig. 1D). Strikingly, we detect limited NURF remodeling of WT nucleosomes at 8°C, while there is substantial residual ATP hydrolysis at the same temperature, implying an uncoupling of ATPase activity from nucleosome remodeling at refractory temperatures (Fig. 2C). These findings taken together demonstrate that the enhanced susceptibility to productive nucleosome remodeling observed with weakened dyad-proximal energetics cannot be explained by a difference in overall ATP turnover catalyzed by the motor. Rather, they imply that the propagation of remodeling intermediates over the highest energy barrier formed in part by dyad-proximal DNA-histone contacts may serve as a rate limiting step to nucleosome remodeling. Alternatively, the substantial non-productive ATP hydrolysis at temperatures incompatible with nucleosome remodeling may represent a shift in the chemo-mechanical coupling which scales with dyad-proximal energetics.

**Figure 2:**
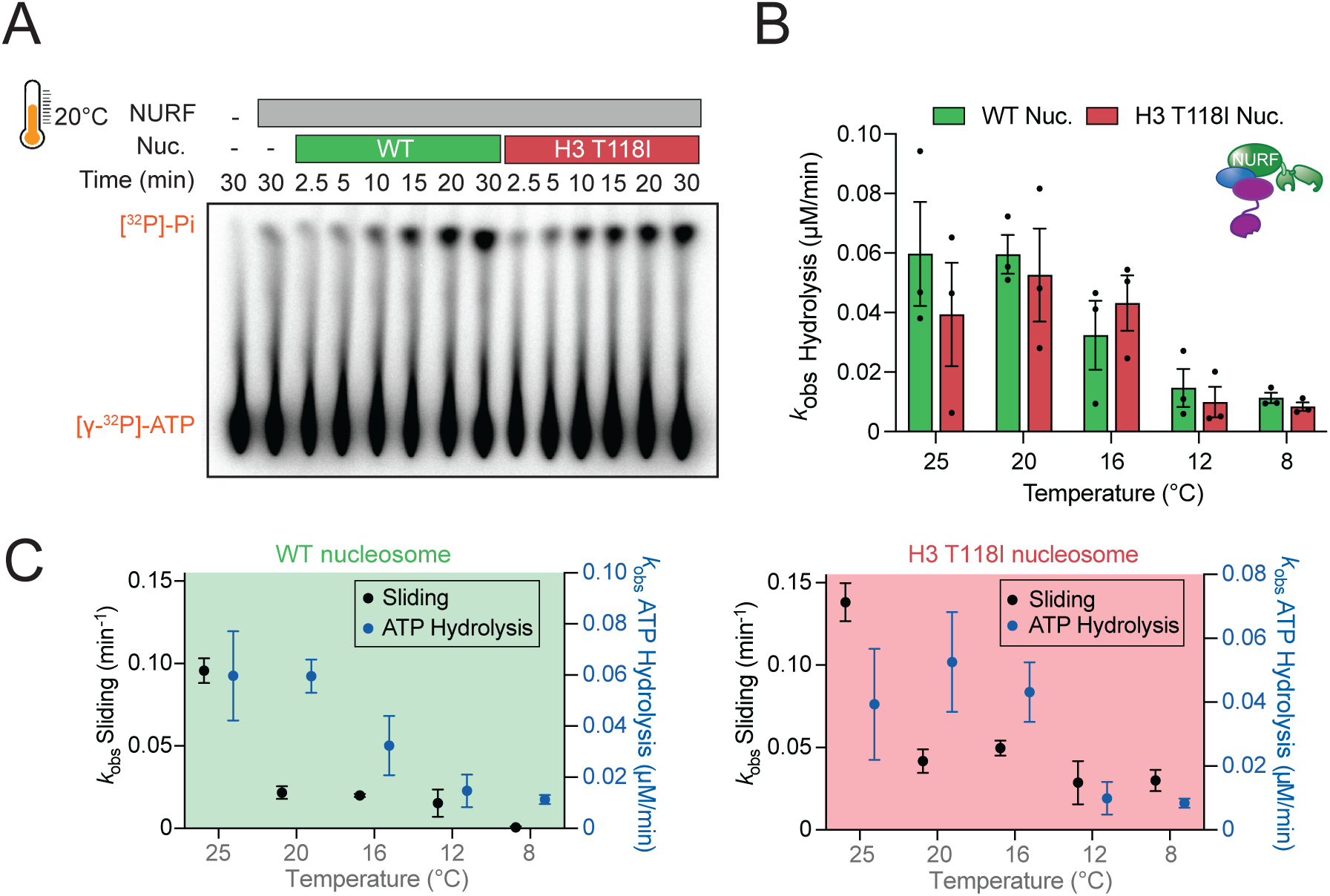
NURF hydrolyses ATP at similar rates with WT and H3 T118I nucleosomes. (A) Representative thin layer chromatography assessing ATP consumption by NURF at 20°C for WT and H3118I nucleosomes. (B) Mean observed initial rates for ATP hydrolysis from three independent experiments with WT and H3 T118I nucleosomes over time across a range of temperatures. Error from three independent replicates is reported in s.e.m. (C) Comparison of nucleosome remodeling and ATPase activity rates as a function of temperature. Nucleosome remodeling (black; left y-axis) and ATP hydrolysis rates (blue; right y-axis) as a function of temperature (gray) for WT (light green fill) or H3 T118I (pink fill) nucleosomes. Points represent the mean rates, and error is reported in s.e.m.

### Intervening energetics on side of remodeler action contributes to the energetic barrier to nucleosome remodeling

In addition to histone-level determinants, we sought to explore sequence-dependent DNA wrapping energetics as a distinct potential contributor to the energetic barrier to nucleosome remodeling. Despite the 601 positioning sequence approaching the ideal thermodynamic parameters for wrapping around the (H3/H4)_2_ interface (56, 57), prior single-molecule DNA unzipping measurements revealed an energetic asymmetry on each half of the sequence (38, 40). This is tracible to the asymmetry of flexible TA dinucleotide steps at minor groove contact sites on either side of the dyad (Supplemental Fig. 7A) (58), whereby the “TA-rich” half displays a higher local stability as compared to the “TA-poor” half (40). Thus, we speculated that the TA-rich half of 601 spanning from SHL2 to the dyad may present a higher barrier towards the propagation of remodeling intermediates due to its more favorable local wrapping energetics, while the TA-poor half could be more accommodating towards their propagation. Whereas the H3 T118I mutant impacts the energetics on both sides of the dyad, we reasoned that the asymmetric stabilities of the 601-positioning sequence could be leveraged to define which side of the dyad-proximal contacts, if any, is more critical to the rate limiting step in remodeling.

Given the structure of our unidirectional nucleosomal remodeling substrates, NURF can only adopt a remodeling-competent conformation on one side of the nucleosome. For descriptive purposes, we hereafter refer to this side of the nucleosome, and the SHL positions along it, as the plus (+) side. In our previous measurements, NURF is restricted to bind to and induce structural defects at SHL+2 within the more energetically stable TA-rich side of the 601-sequence (Fig. 3A). To force NURF to initiate remodeling within the less stable TA-poor side, we constructed a 601 derivative—hereafter referred to as 601-[Tet-Flip]—in which the central 73 bp which contacts the (H3/H4)_2_ tetramer has been inverted about the dyad (40) (Fig. 3A, Supplemental Fig. 7A, Supplemental Table 1). Using DNAcycP2, a deep learning tool which predicts the DNA cyclization score (C-score) corresponding to the intrinsic bendability of a given sequence, we confirmed that inverting the orientation of the TA-rich side of the sequence relative to the dyad in the 601-[Tet-Flip] sequence results in reciprocal local flexibility profiles on each half of the nucleosome (99, 100) (Supplemental Fig. 7B). To ameliorate concern that the 601-[Tet-Flip] is markedly different in overall nucleosome formation energetics, we then applied a previously established sequence-based probabilistic model to predict nucleosome energetics (101). As compared to the predicted energetic landscape of the canonical 601 sequence, this model predicts that the global energetics of 601-[Tet-Flip] is substantially preserved despite having disparate local flexibilities on each half of the sequence (Supplemental Fig. 7C). These biophysical predictions together imply that although 601 and 601-[Tet-Flip] display similar predicted global energetics, their designs force NURF to initiate productive remodeling in distinct energetic contexts spanning SHL+2 and the dyad.

**Figure 3:**
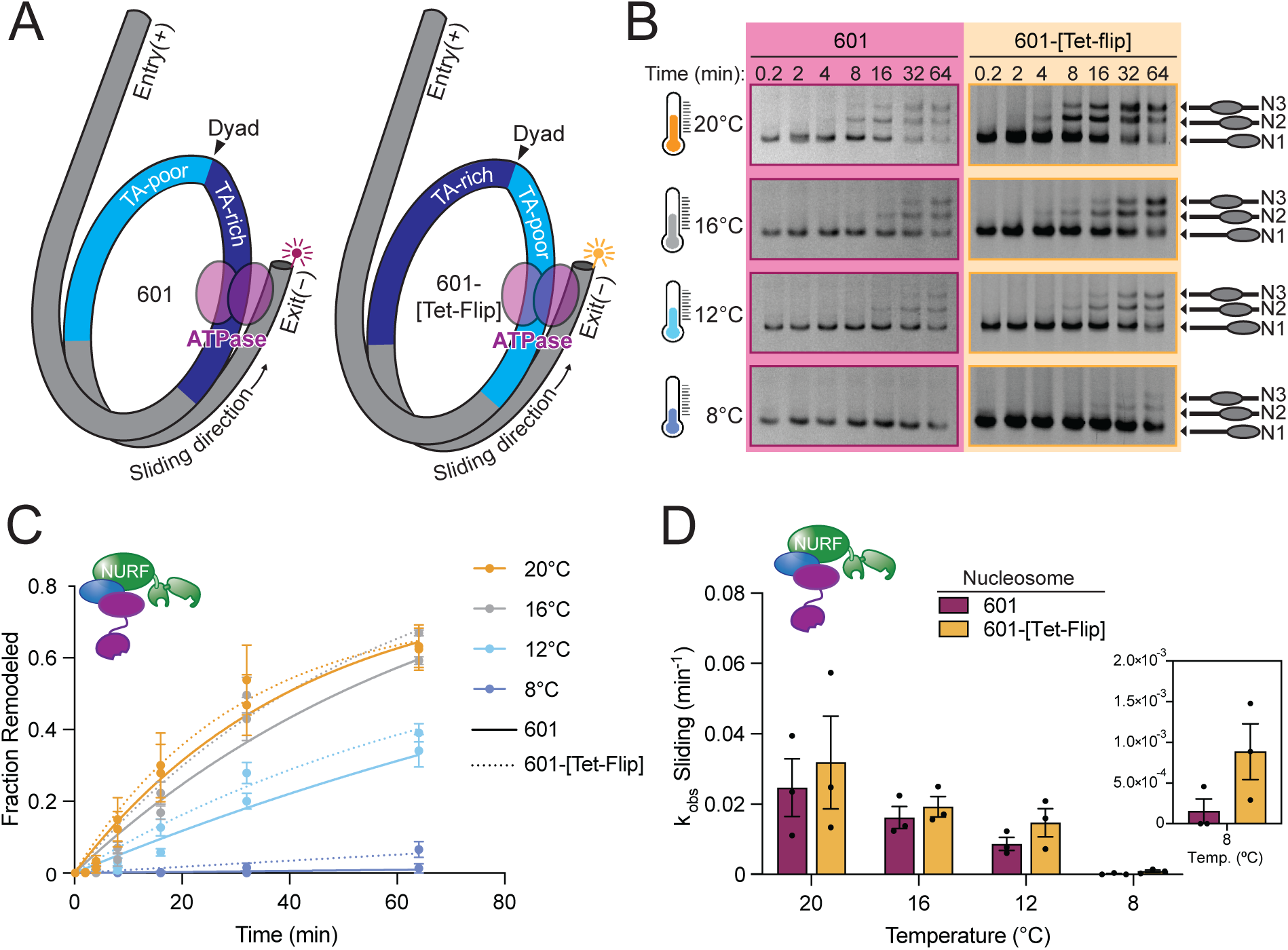
NURF remodels nucleosomes with weaker DNA-histone energetics between SHL+2 and the dyad more rapidly. (A) A cartoon depicting the superhelical arrangement of fluorescently-labeled 601-[Tet-Flip], which inverts the central 73 bp of the 601 sequence that contacts the (H3/H4)_2_ tetramer in our unidirectional 194 bp nucleosome substrate. Compared to nucleosomes utilized in Figure 1, which force NURF to remodel in the TA-rich side of the 601-positioning sequence, 601-[Tet-Flip] restricts NURF to remodel in the TA-poor side that have weaker histone-DNA energetics. (B) Representative dual-color remodeling assay gel shifts depicting the remodeling of WT nucleosomes reconstituted on 601 (dark magenta; Cy3) and 601-[Tet-Flip] (gold; Cy5) over time across temperature. (D) Kinetic fits for the mean fraction of 601 and 601-[Tet-Flip] remodeled by NURF over time across a range of temperatures. Error is represented as s.e.m of 3 independent replicates. (D) Mean *k_obs, sliding_* of 601 and 601-[Tet-Flip] nucleosomes remodeled by NURF at each temperature assayed from three independent experiments with error represented as the s.e.m. Inset zooms in on the *k_obs, sliding_* measured at 8°C.

We then performed nucleosome remodeling assays using WT nucleosomes reconstituted on either canonical 601 or 601-[Tet-Flip] positioning sequences to better understand the rate impact of local intrinsic-sequence energetics. In contrast to previous measurements which suggested an apparent sequence-independent nucleosome remodeling rate for the related ACF complex (66), we find that NURF remodels 601-[Tet-Flip] nucleosomes at a slightly higher rate compared to 601 nucleosomes across most temperatures (Fig. 3B-D, Supplemental Fig. 8). As temperatures decrease, the difference in the apparent *k_obs, sliding_* between the two nucleosomal substrates becomes more accentuated. Notably, while 8°C is largely refractory to the remodeling of 601 nucleosomes, we detect remodeling of 601-[Tet-Flip] nucleosomes at this temperature (Fig. 3B-C). This is consistent with the reduced local stability of the TA-poor half of the sequence being more permissive of the propagation of remodeling intermediates from SHL+2 towards the dyad. These data suggest that the intervening DNA wrapping energetics between the site of remodeler action and the dyad constitute a nucleosome-intrinsic energetic barrier to which may limit the rate of nucleosome remodeling. Moreover, unlike the dyad-proximal DNA-histone contacts which symmetrically lower the overall height of the barrier, the intrinsic-sequence energetics sampled alter the shape of the barrier.

### Dyad-proximal energetics constitute a conserved barrier to nucleosome remodeling

Given the similarity between ISWI and CHD remodeler subfamilies, we asked whether the remodeling catalyzed by a representative CHD subfamily member is also sensitive to the nucleosome-intrinsic energetic features. Remodelers of the ISWI subfamily, such as NURF, exist as multiprotein complexes comprised of dedicated ATPase subunits supported by various ancillary subunits which underlie complex specialization and refine biochemical activities (67, 104, 108). In contrast, many CHD subfamily remodelers display robust biochemical activity as a monomeric ATPase motor subunit, though they may act in concert with other nuclear factors involved in transcriptional elongation and histone modification (68, 95, 109–111). Excluding complex composition, however, the ATPases of the ISWI and CHD subfamilies are the most closely related in terms of their biochemically characterized activities on end-positioned nucleosomes *in vitro* (25, 89, 105, 112), motor subunit domain structure and the regulatory mechanisms which govern their catalytic activities (31, 95, 107, 113–116) (Fig. 4A). Should the CHD subfamily also display sensitivity to dyad-proximal DNA-histone contact strength, it might suggest that this a common property among nucleosome remodelers. To address this question, we employed the same nucleosome remodeling assays using the well-studied *S. cerevisiae* CHD subfamily remodeler, Chd1 (Supplemental Fig. 1B, C). Analogous to human NURF remodeling, we find that the nucleosome remodeling activity of budding yeast Chd1 also shows a temperature-dependence whereby the observed fraction of nucleosomes remodeled and the apparent *k_obs, sliding_* declines as a function of temperature (Fig. 4B-C, Supplemental Fig. 9). However, unlike NURF activity with generally tapers monotonically with temperature decline, the temperature-dependent diminution of Chd1 nucleosome remodeling activity transitions much more sharply at 12°C (Fig. 4B-C). Across all temperatures queried, Chd1 remodels H3 T118I nucleosomes with an apparent two- to five-fold increase in *k_obs, sliding_* relative to WT nucleosomes (Fig. 4D-E). At 8°C, we find that Chd1 is still able to remodel H3 T118I but not WT nucleosomes, consistent with the reduction in the dyad-proximal DNA-histone contacts increasing the likelihood for the productive remodeling by Chd1.

**Figure 4:**
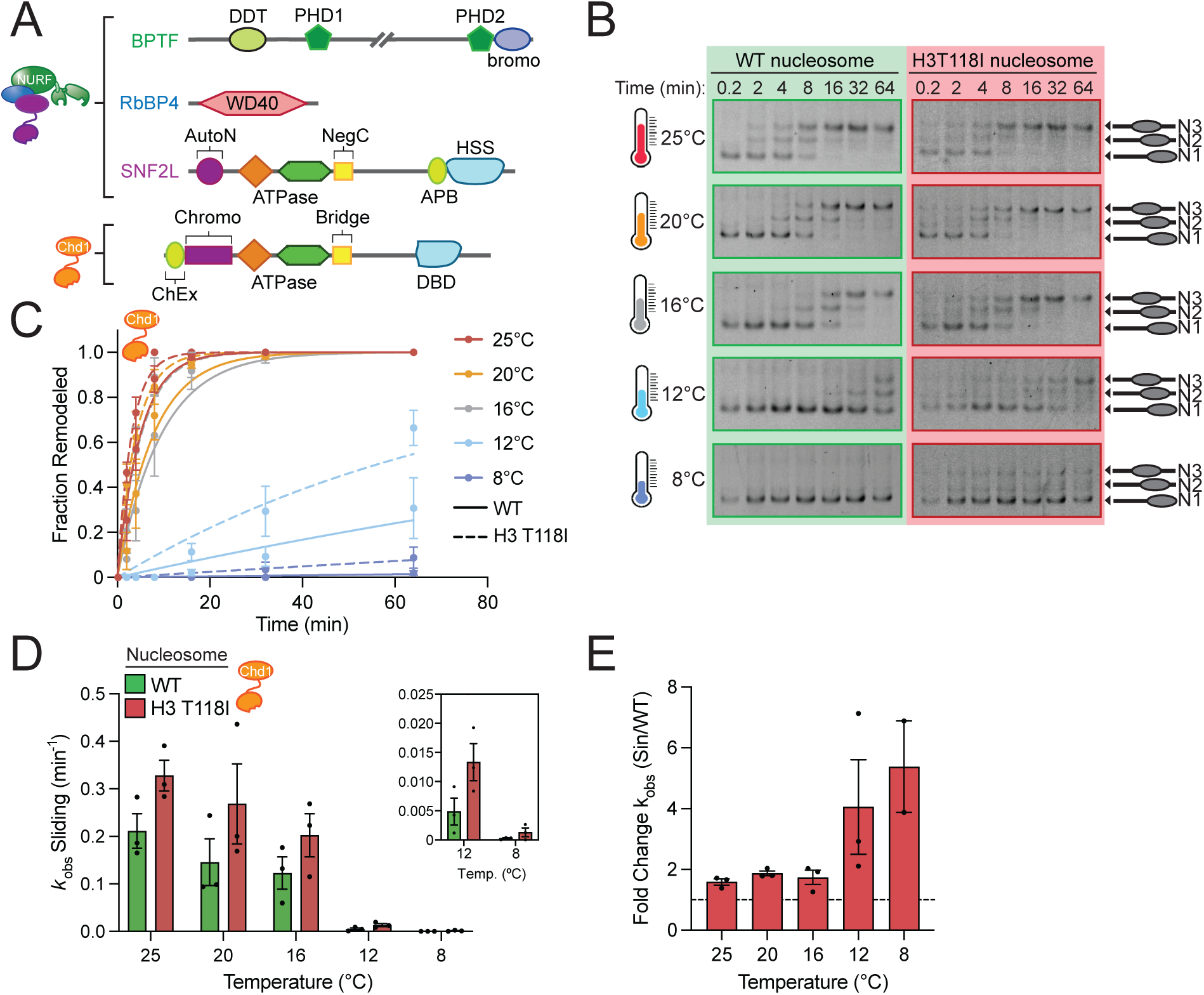
Weakening of dyad-proximal DNA-histone contacts via Sin mutation similarly enhances the nucleosome remodeling rate of the distinct remodeler Chd1 across temperature. (A) Comparison of domain and motif organization of the full human NURF complex of the ISWI subfamily (90, 107, 113) compared to the single subunit *S. cerevisiae* chromatin remodeler Chd1 of the CHD subfamily (95, 114–116). Functionally related domains in each ATPase subunit are color- and shape-matched. (B) Representative gels depicting the remodeling of WT (green; Cy3) and H3 T118I (red; Cy5) nucleosomes over time across a range of temperatures by Chd1. (C) Quantification of the average fraction of each nucleosome remodeled by Chd1 at each assayed temperature as a function of time. Error is represented as s.e.m. for three independent replicates. (D) Mean *k_obs, sliding_* for the Chd1-catalyzed sliding of WT and H3 T118I nucleosomes at each temperature. Error is represented as s.e.m. Inset plot zooms into a much smaller range of sliding rates for 12°C and 8°C. (E) Replicate-matched fold change *k_obs, sliding_* (Sin/WT) for Chd1 remodeler across temperature. Dashed line represents a fold change equivalent to 1. The bar depicting the mean fold change at 8°C represents two of three replicates given the lack of detectable remodeling in one replicate. Error is depicted as s.e.m.

Next, we measured Chd1 nucleosome remodeling activity on nucleosomes with disparate intervening intrinsic-sequence energetics between SHL+2 and the dyad using our 601-[Tet-Flip] substrate. In agreement with previous reports of Chd1 displaying a directional bias in remodeling towards the TA-poor side of 601 (68, 72, 74), we find an increase in the apparent *k_obs, sliding_* for 601-[Tet-Flip] nucleosomes as compared to 601 (Fig. 5A-C, Supplemental Fig. 10). Curiously, we detect a residual population of N1-like species with 601-[Tet-Flip] nucleosomes which fails to fully diminish (Fig. 5A-B). Regardless, we observe that as the reaction temperatures decreases from 20°C to 12°C, the apparent *k_obs, sliding_* increases up to 3-fold (Fig. 5D). Consistent with the weaker histone-DNA energetics on the TA-poor side spanning from SHL+2 to the dyad lowering the energetic barrier to nucleosome remodeling by Chd1, we observe substantial remodeling of 601-[Tet-Flip] nucleosomes at temperatures refractory to the remodeling of 601 nucleosomes (Fig. 5A-D). These findings together suggest that both dyad-proximal contact and local sequence-dependent energetics spanning from SHL+2 to the highest energy barrier at the dyad may together give rise to a conserved, rate-limiting nucleosome-intrinsic barrier to remodeling.

**Figure 5:**
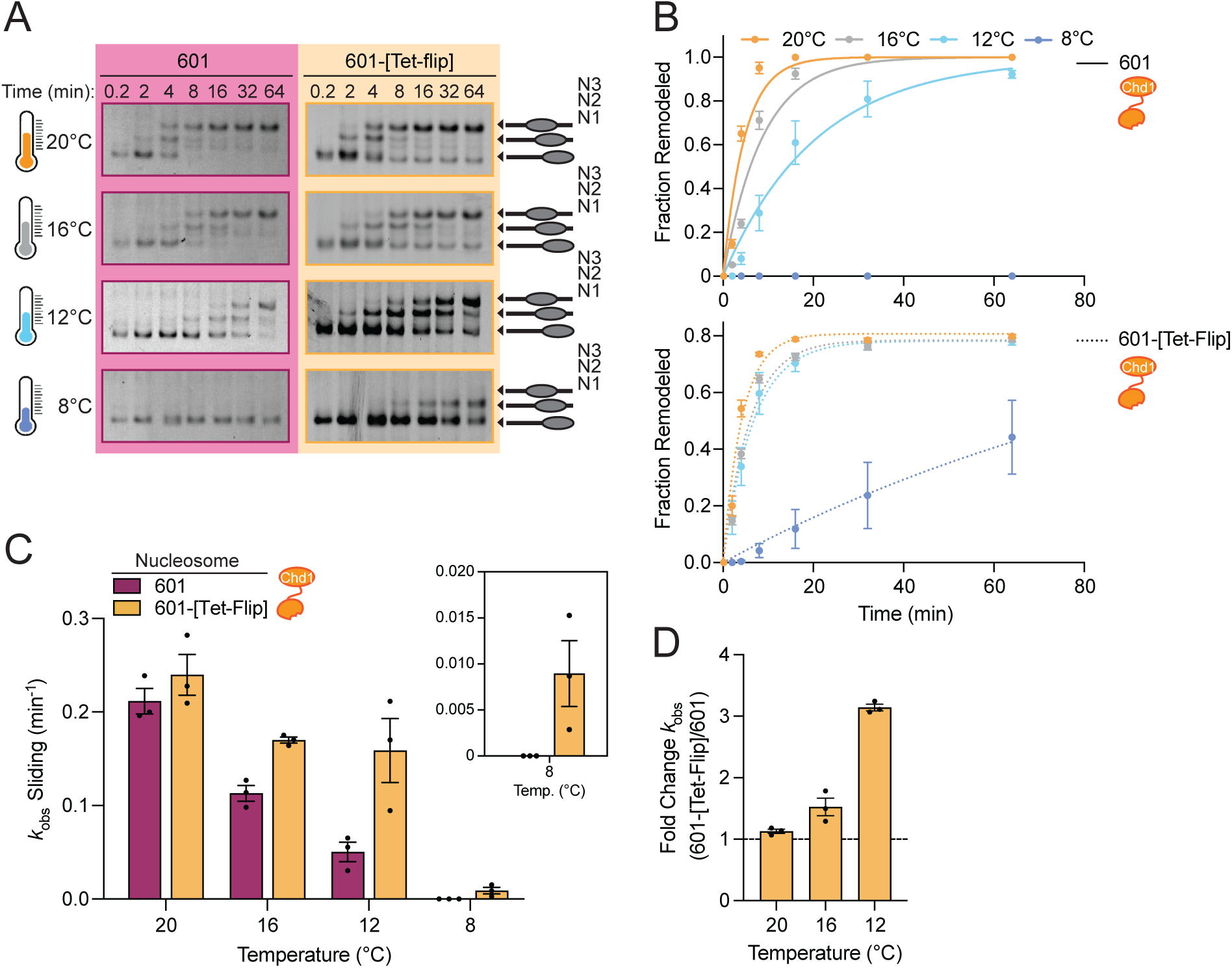
Asymmetric TA dinucleotide content near the site of Chd1 activity alters nucleosome remodeling kinetics. (A) Representative gels depicting the simultaneous remodeling of 601 (dark magenta; Cy3) and 601-[Tet-Flip] (gold; Cy5) nucleosomes over time across a range of temperatures by Chd1. (B) Time courses of the average fraction of nucleosomes slid by Chd1 across temperatures in at least three independent experiments. For clarity, the two different nucleosomes are presented on separate plots: (top) solid lines represent the fit of 601 nucleosome remodeling, (bottom) dotted lines represent the quantification of 601-[Tet-Flip] nucleosomes. (C) Mean *k_obs, sliding_* of the Chd1-catalyzed remodeling of 601 (magenta) and 601-[Tet-Flip] (gold) nucleosomes at each temperature from at least three independent experiments. Graphical inset presents a zoomed in view of the remodeling rate constant at 8°C. Error is reported in s.e.m. (D) Replicate-matched fold change *k_obs, sliding_* (601-[Tet-Flip]/601) measured for Chd1. Dashed line indicates a fold change of 1. The 8°C series was excluded as there was no detected sliding of 601 nucleosomes.

## DISCUSSION

Enzymatic remodeling necessitates overcoming the inherent energetic constraints posed by nucleosomal structure, which within cells represents a broad continuum of stabilities. Here, we report that dyad-proximal DNA-histone contacts define a nucleosome-intrinsic energetic barrier to nucleosome remodeling for at least two of the four subfamilies of remodelers, ISWI and CHD. Through defined alterations of the local histone-DNA contacts and by varying the kinetic energy in the system by temperature, we find that both human NURF and yeast Chd1 remodeling rates are dependent on the intervening energetics between the nucleosome dyad and the remodeler’s site of action at SHL2. Conversely, we find ATPase motor activity independent of these nucleosome variations. Our observations demonstrate that the propagation of distorted DNA remodeling intermediates from their site of introduction over the highest energy barrier at the nucleosome dyad may be the rate-limiting step of the remodeling reaction for ISWI and CHD remodelers, arguing for potential conservation of this property. Taken together, our findings establish intrinsic nucleosome energetics as a critical determinant of nucleosome remodeling efficiency, which in part may tune remodeling outcomes within cells.

### Propagation of remodeling intermediates over the dyad as a unifying energetic barrier to nucleosome remodeling

Many structural studies of remodelers in complex with nucleosomes have revealed the conformational dynamics of the motor translocation cycle and its coupled DNA deformations proximal to SHL2 (79, 81, 82, 116–119). In an apo- or ADP-bound state representing the post-hydrolysis stage, these structures reveal that the RecA-like lobes of the motor bound to SHL2 adopt an open conformation which induces local distortion of DNA displaced towards of the dyad (Fig. 6A, step 1) (79, 81, 82, 116–119). Critically, the observation that this defect forms in the absence of nucleotide suggests that the free energy of nucleosome binding alone is sufficient to drive the formation of local distortions in the DNA at SHL+2 and highlights the inherent plasticity of DNA within the region (120, 121). Synchronous with the local DNA distortions at SHL2 upon remodeler binding is the intake of DNA from the entry-side of the nucleosome (Fig. 6A, step 1) (73, 86, 122). Upon ATP binding, the motor undergoes a conformational switch which directionally ratchets the locally distorted intermediate to the other side of the motor binding site (Fig. 6A, step 2) (82, 86), licensing the defect for propagation towards the dyad (Fig. 6A, step 3). ATP hydrolysis then conformationally resets the remodeler into a state poised for re-entry into another translocation cycle should the motor not dissociate. A structure capturing the furthest propagated remodeling intermediate was recently resolved (82) in which the defect has fully rectified into a single base-pair bulge centered at SHL2 between the motor’s lobes. However, there is no structural information that reveals how this DNA distortion directly within the motor module is propagated through the rest of the nucleosome core particle, despite this aspect of remodeling appearing rate-limiting in all of our experiments.

**Figure 6:**
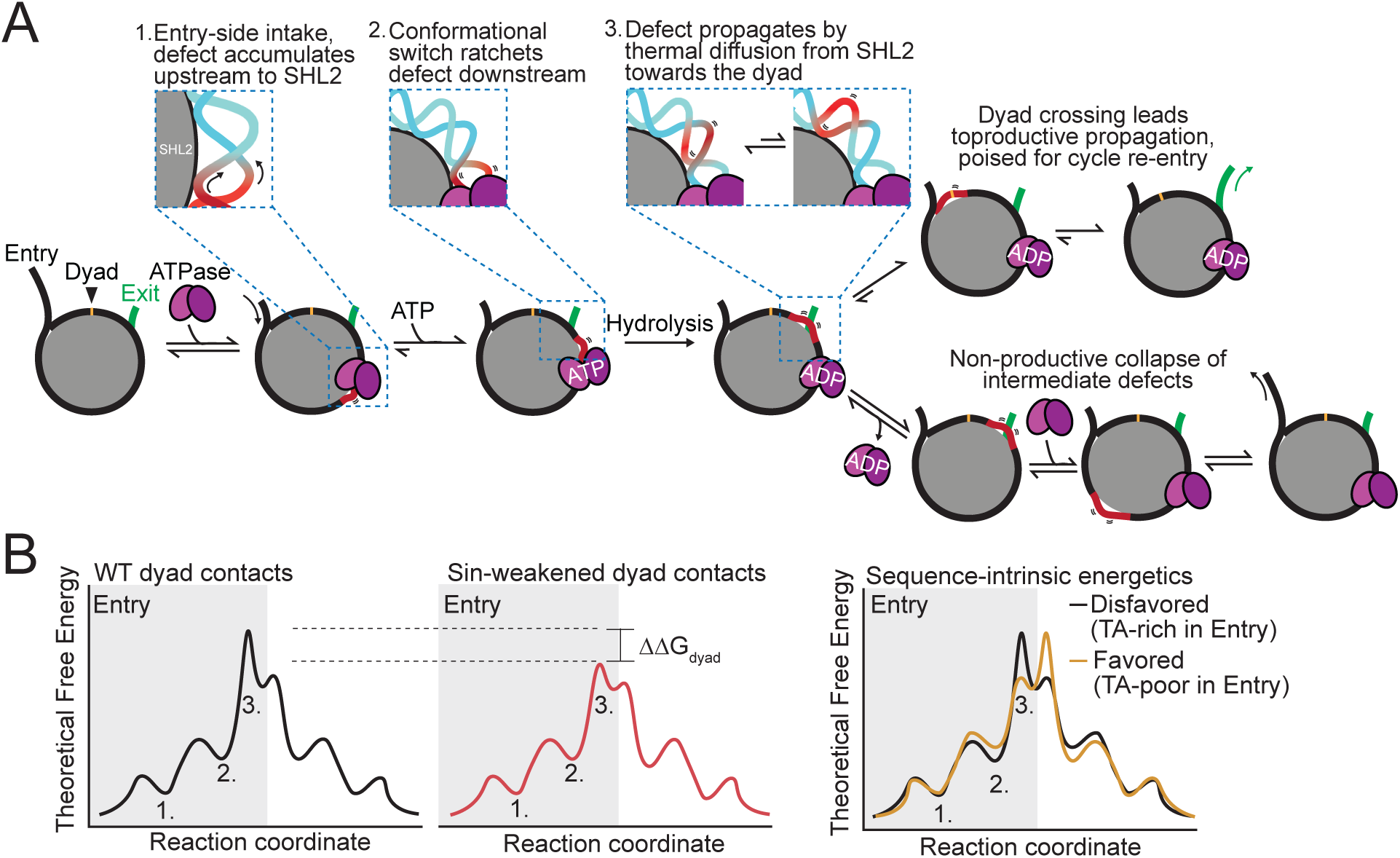
A model of ISWI/CHD1 remodeling depicting outcomes for surmounting, or failing to surmount, the nucleosome-intrinsic rate-limiting barrier to nucleosome sliding between the SHL+2 and the dyad. (A) A cartoon schematic depicting the remodeling cycle including the rate-limiting propagation step. Upon binding of a remodeler’s motor domain (purple) to the nucleosomal DNA at SHL2, a remodeling intermediate with distorted DNA structure accumulates at SHL2 coincident with entry side DNA intake (inset 1). Upon ATP binding, a conformational switch of the motor ratchets intermediate defects downstream (inset 2). Once downstream, remodeling intermediate defects must then propagate towards the dyad and surmount the dyad proximal energy barrier (inset 3). This step may occur before or after hydrolysis—we have drawn it after such that the cycle can reinitiate by conformationally resetting the motor. At this stage, the distorted intermediate can either productively propagate past the dyad, resulting in positional change as indicated by the increase in length on the green exit-side DNA, or collapse back to the ground state non-productively. The latter may or may not include motor dissociation. The intermediate defects are depicted in red and the dyad starting position is designated by the gold hashmark. (B) Theoretical multistep free-energy profiles depicting the influence of dyad-proximal and intrinsic-sequence energetics on nucleosome remodeling. The numbering of each energy well corresponds with the number of inset illustrated in panel A. Gray shading corresponds with the entry-side (+ side) of the nucleosome. The height of the final energy barrier is higher for WT nucleosomes as compared to nucleosomes with perturbed dyad-proximal DNA-histone contacts (i.e., Sin H3 T118I; red). The shape of these two profiles is otherwise similar as intermediate defect formation and ratcheting occur away from the dyad. The sequence-intrinsic contribution is orientation-dependent as the overall height has not necessarily changed, but the shape of free-energy landscape has. When remodeling in sequence context that breaks more thermodynamically favored histone-DNA contacts as compared to a more thermodynamically disfavored sequence (gold), the theoretical position of the energy wells becomes variable as it may also be easier to form distorted intermediates.

It has been previously speculated that remodelers act as Brownian ratchets which upon introducing a DNA deformation, restrict its thermal energy driven propagation towards the dyad by preventing collapse of the distortion back towards the nucleosomal entry (83–86). However, this mechanism has not been explicitly tested, nor has the possibility that the propagation of this transiently trapped remodeling intermediate may limit the rate of the remodeling reaction.

Our data provides compelling support for both ideas. Consistent with kinetic energy-driven propagation of remodeling intermediate defects past the dyad likely serving as a rate-limiting step, our nucleosome remodeling measurements revealed a several-fold rate decline in a temperature regime where there are no substantial changes in ATPase activity (Fig. 1B-E, 2B). Strikingly, ATP hydrolysis persists at temperatures that are completely refractory to remodeling (Fig. 2B). The reduced chemo-mechanical coupling between ATP hydrolysis and nucleosome remodeling at these temperatures plausibly represents the non-productive collapse of a higher energy remodeling intermediate which failed to efficiently propagate over the dyad. In this case, we envision that the trapped remodeling intermediate could escape not by breaking the dyad-proximal histone contacts, but through the loss of motor engagement at SHL2 with subsequent progression back to the nucleosomal entry site (Fig. 6A). In support of this potential mechanism, we observe that the apparent coupling between ATP consumption and remodeling improves when dyad-proximal DNA-histone contacts are weakened, consistent with a reduction in the barrier height imposed by local dyad energetics. Recent smFRET measurements using human CHD4 also reported a moderately high propensity for sharp of changes in FRET induced upon nucleosome binding in a closed conformation, providing further support for a mechanism of defect collapse upon motor disengagement (122). Alternatively, reduced ATPase coupling to remodeling could manifest as non-productive catalytic cycles during DNA deformation as postulated by a recent ADP-bound structure lacking any apparent DNA distortion (82). At present, the relative proportion of these two mechanisms that would result in effectively unproductive remodeling while consuming ATP is indeterminant.

We propose a nucleosome-centric energetic model to describe the remodeling reaction which integrates our results with previous structure and biochemistry (Fig. 6B) (38–41). Each phase within the energy profile corresponds to distinct steps within the translocation cycle (for simplicity, considered only in the direction that our assays restrict): 1.) remodeler engagement and formation of remodeling intermediates at SHL+2; 2.) nucleotide-driven ratcheting of the motor that culminates in a 1bp bulge defect immediately adjacent to the motor lobes; and 3.) propagation of the remodeling intermediate confined between SHL+2 and the dyad. This model presents a rate competition between propagation, involving breaking histone-DNA contacts up to the dyad in the forward direction, and motor dissociation to release the DNA defect back toward the nucleosomal entry site. Importantly, the largest barrier height within the model— representing propagation over the dyad—is tunable by both the strengths of the DNA-histone contacts between the dyad and SHL+2. For clarity, we have depicted differences in each multistep free energy profile exclusively within the nucleosomal entry side, while keeping the profile shape constant on the other side (Fig. 6B). The initial engagement of the motor to SHL+2 in an open conformation compatible with remodeling intermediate formation (i.e., ADP-bound) represents the first energy well, whereby disengagement of the motor from its contacts at SHL+2 allows for a backwards slipping towards the pre-defect ground state. As the contacts between the remodeler and the nucleosome are multivalent, motor disengagement from SHL+2, here or at any later stage, may not represent complete dissociation of the full remodeler from the nucleosome. Other contacts, such as those with extranucleosomal DNA (123–125), the nucleosomal acidic patch (74, 107, 126), and potentially other nucleosomal surfaces which together contribute to the overall binding avidity may facilitate in maintaining association even in the event of lost motor domain-SHL2 binding. Once the defect has been trapped between SHL2 and the dyad, the intermediate must then overcome the energetic barrier posed by DNA histone contacts near the dyad for a successful translocation cycle. Our measured larger apparent *k_obs,_* _sliding_ of H3 T118I and 601-[Tet-Flip] nucleosomes, especially at temperatures refractory towards the remodeling of WT nucleosomes, implies that the height of this terminal barrier is in part contingent on the local contact strength near the nucleosome dyad.

In contrast to previous measurements which suggest DNA sequence-independent nucleosome remodeling rates for ISWI subfamily remodelers (66), we find that the rate of nucleosome remodeling for NURF displays dependence on the underlying DNA sequence near SHL2 (Fig 3). One explanation for this difference is the design of our nucleosomal substrates which restrict NURF to unidirectional remodeling, thus ensuring that our apparent rate constants are minimally confounded by bidirectional movements (Supplemental Fig. 2). Without this strictly enforced unidirectionality, two steps in one direction and one in reverse—collectively three remodeling steps—would be indistinguishable from a single forward step, limiting the sensitivity of the assay to distinguish what are mostly less than twofold rate differences in our experiments. Moreover, our measurements using Chd1 are in agreement with previous work which demonstrated a bias in remodeling nucleosomes towards the TA-poor side of the 601 positioning sequence (Fig. 5) (68, 72), implying that the intervening DNA sequence spanning from SHL+2 to the dyad may modulate the apparent remodeling rates. For instance, the TA-poor side, which has a single TA dinucleotide step, has been shown to be less salt stable (127), is more easily unwrapped (40, 58), and has a lower predicted intrinsic flexibility (Supplemental Fig. 7B), accounting for the lower energetic cost for remodeling from this side. Thus it is plausible that this discrepancy may augment the formation and/or propagation of the remodeling intermediates during the translocation cycle. This possibility is supported, in part, by prior single-molecule measurements which report a longer lag time between observable nucleosomal entry and exit DNA movements when a remodeler is forced to initiate remodeling in the TA-rich half (73). However, it remains unclear whether this lag is representative of remodeling intermediate defect formation or propagation, though our data supports the latter.

### How histone modifications and variants may tune nucleosome remodeling in cells

Given the substantial contribution of dyad-proximal DNA-histone contacts to nucleosome stability, it is unsurprising that the Sin mutations manifest in myriad deleterious phenotypes in cells (128–131). Though H3 T118I reduces these stabilizing contacts (51–53), it is plausible that the dependence of remodeling rate on dyad-proximal contact strength observed here reflects a more general mechanism by which histone post-translational modifications (PTMs) transiently tune remodeling in cells. A subset of PTMs located on the lateral edge of the histone octamer has been implicated in disrupting DNA-histone contacts in a manner dependent on where in the nucleosome they reside (46–48, 132, 133). For example, H3K56ac is positioned near the entry/ exit sites of the nucleosome and has been shown to promote heightened nucleosomal breathing and accessibility to sequences within the nucleosome with comparatively modest remodeling effects (44, 133). Conversely, PTMs near the nucleosomal dyad, such as H3K115ac and H3K122ac, are found within active promoters or enhancers and are associated with nucleosome fragility *in vivo* (134, 135)*. In vitro,* these modifications are associated with elevated thermal mobilization (46, 48, 49) and largely recapitulate the *in vitro* properties of Sin mutations (51–53). An especially relevant PTM is the phosphorylation of H3 T118, which directly perturbs the same dyad-proximal contact emphasized in this study. In addition to its destabilizing properties observed *in vitro* (47), H3 T118ph plays an essential role in mitosis and is subject to tight temporal regulation, with prolonged phosphorylation associated with defects in chromosome alignment, compaction, and cytokinesis (128). Thus, PTMs near the dyad on the lateral edge may serve a critical cellular role by reversibly disrupting the highest energy barrier of the nucleosome. Although the effects of lateral edge PTMs on nucleosome stability have been well characterized, our understanding of their possible influence on enzyme-catalyzed remodeling rate remains limited. However, our measurements using H3 T118I as an acute dyad perturbation provides a kinetic framework for understanding how these modifications may tune nucleosome remodeling in cells.

Beyond histone PTMs, the inclusion of non-canonical histone variants may also alter nucleosome remodeling outcomes in cells beyond exclusively weakening the dyad-proximal energetics. Perhaps the best understood of these variants is H2A.Z (29). H2A.Z has been previously shown to stimulate both the nucleosome remodeling and ATPase activities of ISWI remodelers beyond that of canonical nucleosomes, in part due to an expanded acidic patch which is thought to enhance the interactions with remodelers (97, 136, 137). Several lines of evidence further point to a heightened positional lability of H2A.Z-containing nucleosomes as compared to canonical nucleosomes (9, 138), though this may be a product of both association with other destabilizing non-canonical histone variants (i.e. H3.3) (139, 140) and weaker internal histone-histone interactions (136) as the DNA-histone contact architecture is practically identical. Another notable case is the highly labile H2A.Z/H3.3 double variant nucleosome found adjacent transcriptional start sites of highly expressed genes (140). It has been proposed that these nucleosomes, which are highly salt sensitive (139), act as placeholders to restrict more stable nucleosomes from encroaching into the region (140). It may be possible that these H2A.Z/H3.3 nucleosomes are more readily repositioned off of transcriptional start sites by remodelers, thereby facilitating easier access by the transcriptional machinery. If and how histone variants alter the energetic barriers of nucleosome remodeling, both independent of and in tandem with acute dyad-proximal energetic perturbations, will be an important avenue for future studies.

### Fine tuning nucleosome positioning through sequence-intrinsic susceptibility to nucleosome remodeling

Our data, alongside other reports (68, 73, 74), argue that the sequence-intrinsic energetics of nucleosomal DNA may also influence the general susceptibility of a given nucleosome toward enzymatic remodeling. For instance, our finding that the intervening energetics spanning SHL+2 and the dyad modulate the energetic barrier to defect propagation during remodeling complement earlier measurements with Chd1 which established a role for DNA sequence in biasing directionality (68) and alter the coordinated dynamics of entry and exit DNA during a remodeling reaction (73). Though it has been demonstrated previously that eukaryotic DNA has, to some extent, encoded sequences which favor nucleosome formation (141), the majority of nucleosome positions in cells cannot be explained by favorable sequence preferences alone (64, 141). However, it is formally possible that the apparent nucleosome positioning “code” observed for more well-positioned nucleosomes (61, 63–65) represents the interplay between a nucleosome’s thermodynamically preferred position at equilibrium and the susceptibility for that nucleosome to be remodeled. For example, a nucleosome with a broad occupancy profile may be more susceptible to its redistribution across several nearby rotational settings should the underlying sequence-intrinsic energetics be near-equivalent but imperfect. Conversely, a sequence-positioned nucleosome may be a poorer remodeling substrate, reinforcing its positioning to a greater extent than the intrinsic nucleosome wrapping energetics alone. It is plausible that this apparent sequence-derived positional stability of a nucleosome, or lack thereof, has subtle gene regulatory roles in unanticipated ways. For instance, nucleosome-dense chromatin regions which display stochastic accessibility, often regarded as noise in scATAC-seq datasets, were recently shown to be enriched for destabilizing poly(dA:dT) tracts that enable the expression of medullary thymic epithelial cell transcriptional programs (142). Taken together, relatively modest differences in sequence-intrinsic nucleosomal energetics may fine tune nucleosome positioning through subtle changes in remodeling permissibility, which in turn may have broader consequences for transcriptional outcomes.

## ACKNOWLEDGMENTS

We would like to thank members of the Ruthenburg laboratory at the University of Chicago for insightful discussions, constructive criticism, and meaningful input towards this manuscript. We would like to thank Rohan Shah for providing the original source C++ code used to predict nucleosomal energetics from sequence (available at github.com/shah-rohan/NucEnergy. We also thank Gregory Bowman and Ilana Nodelman of Johns Hopkins University for kindly providing the pDEST17-scChd1 (118–1274) expression plasmid used in this study. This research was supported by the NIH Molecular and Cellular Biology Training Grant T32 GM007183 (to R.A.R. and A.R.B), the Nolan Graduate Research Fellowship Fund (to R.A.R) the Cancer Research Foundation (CRF) Fletcher Scholar (to A.J.R.), and NIH (R35-GM145373 and R01-CA310146 to A.J.R.).

## Author contributions

R.A.R. and A.J.R. conceived and designed the research. R.A.R carried out the remodeler preparation, remodeling assays. R.A.R. and A.R.B. carried out the ATPase assays and generated nucleosomal reagents. R.A.R. conducted all data analyses. A.J.R. supervised the study. R.A.R. and A.J.R. wrote the manuscript. R.A.R. and A.J.R. edited and finalized the manuscript.

## DATA AVAILABILITY

All gel, TLC plate images, their quantifications, and scripts, have been deposited on Zenodo: 10.5281/zenodo.24349175. Additional information required to reanalyze any of the data reported in this paper is available from the lead contact upon request.

---

**Supplemental Figure 1:**
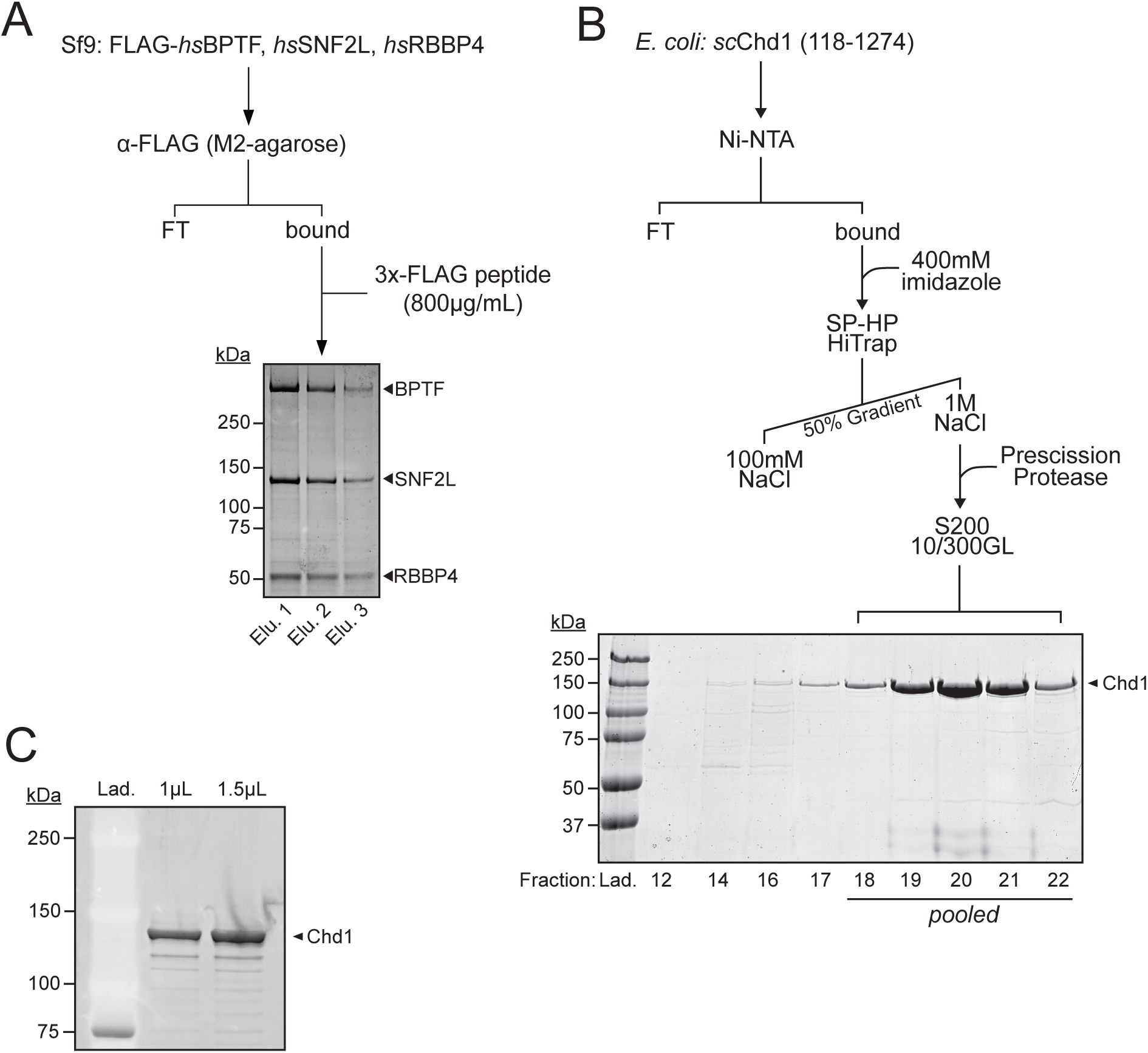
Purification workflow for recombinant human NURF complex (87, 93) and recombinant *S. cerevisiae* Chd1 (118–1274) (95). (A) Sypro Ruby stained Tris-Acetate 3-8% gel depicting three NURF elutions from M2-agarose obtained from a single Sf9 pellet expressing all subunits. (B) Coomassie stained 10% SDS-PAGE gel depicting peak Chd1 fractions after size exclusion chromatography on a Superdex 200 Increase 10/300GL column prior to pooling and concentrating. (C) Pooled and concentrated, purified scChd1 visualized by 10% SDS-PAGE gel stained with Sypro Ruby.

**Supplemental Figure 2:**
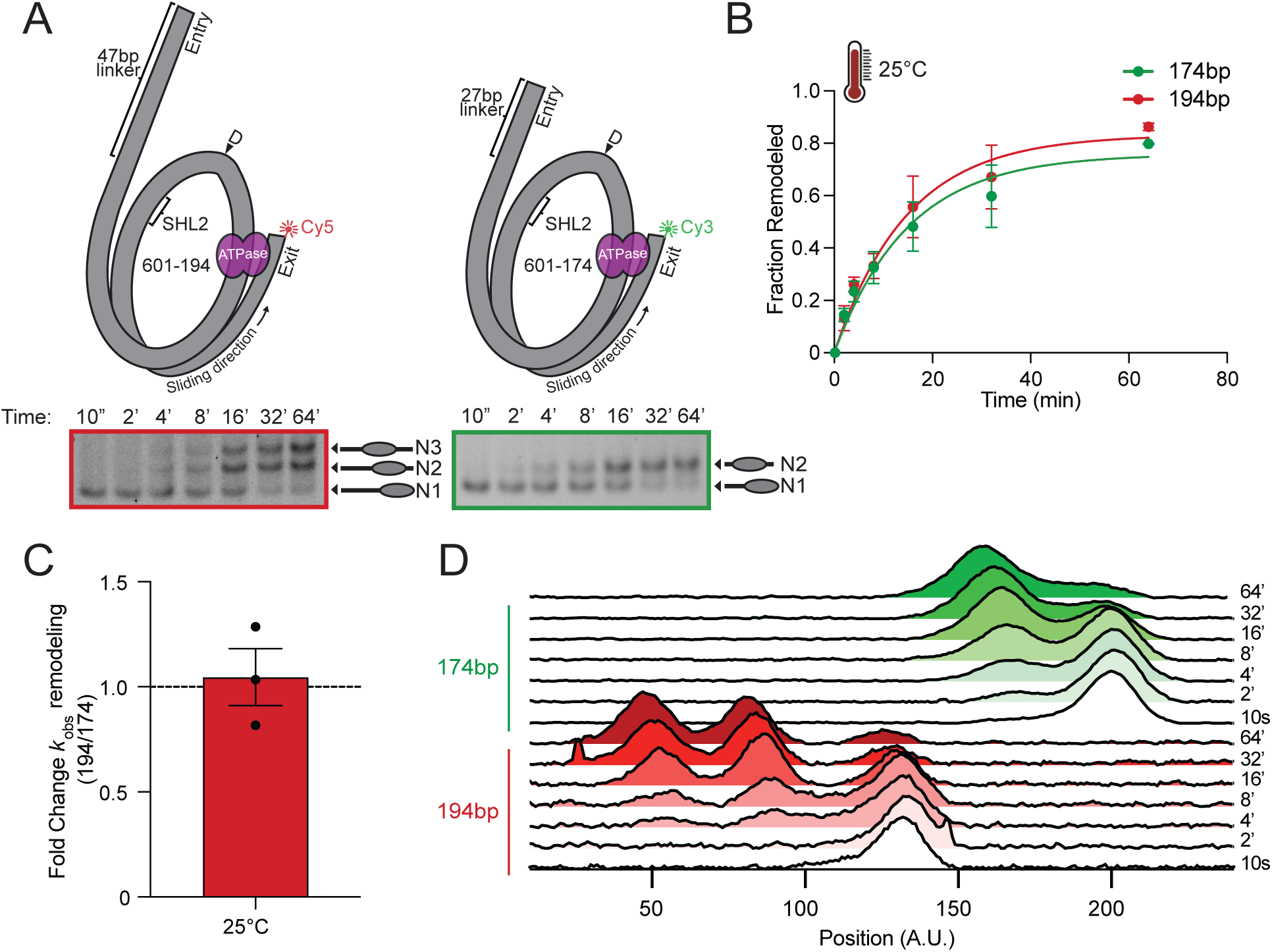
NURF-mediated nucleosome remodeling occurs unidirectionally at similar rates with nucleosomes reconstituted on both 194 bp and 174 bp long DNA fragments. (A) Representative dual-color nucleosome remodeling assay using equimolar concentrations (150 fmol each) of nucleosomes on 194 bp (Cy5, red) and 174bp (Cy3; green) DNA fragments. The cartoon above depicts the linker DNA length disparity between the two nucleosome types. Due to the approximate 20 bp extranucleosomal DNA required for HAND-SANT-SLIDE (HSS) domain engagement and remodeling measured previously for ISWI remodelers, (104, 143), the 174 bp fragment design is predicted to kinetically trap nucleosomes into an N2 position after remodeling. (B) Fraction of nucleosomes remodeled across three independent replicates at 25°C. Error is represented as s.e.m. (C) Relative *k_obs, sliding_* for 194 bp nucleosomes compared to 174bp nucleosomes (*k_obs, sliding_* 19 4bp/*k_obs, sliding_* 174 bp) for NURF. Error is reported in s.e.m. The dashed line at y=1 represents a fold change of 1. (D) Ridgeline density plot depicting the shift in distribution of remodeled nucleosome positions across time calculated via band densitometry of the representative sliding assay in A. Each curve is min-max normalized independently. A higher position value represents faster migrating species while a smaller position value represents slower migrating, remodeled intermediates.

**Supplemental Figure 3:**
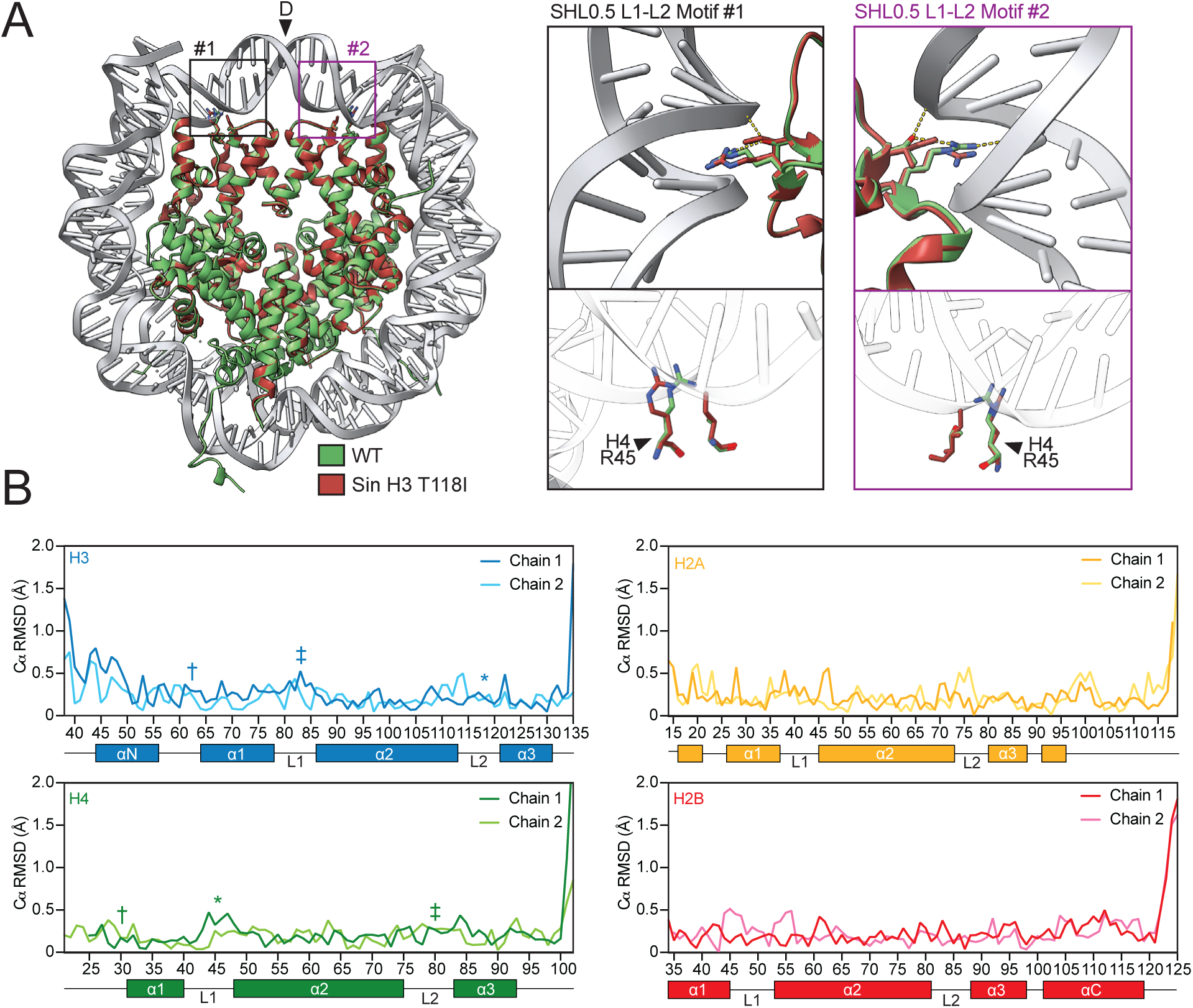
(A) Structural superimposition of WT (green; PDB 1AOI) (1) and Sin H3 T118I (red; PDB 1P3M) (52) spanning between each SHL2. The dyad position is represented by “D”. Only the DNA trajectory for 1AOI is shown, and H3 N-terminal tails are removed for visual clarity. Upper right panel represent close-up views the DNA-histone contact at each SHL0.5 region. Gold dotted lines depict hydrogen bonding as measured by ChimeraX. Bottom right panel illustrates a top-down view of the superimposed H3 T118/H3 T118I and H4 R45 residues. DNA has reduced opacity for visualization. (B) Cα root mean square displacements (RMSD) across all resolved residues for superimposed nucleosome structures as calculated in ChimeraX. Individual traces represent individual copies of each histone (i.e., each individual histone in a pair was compared against its corresponding mate in the other structure). Below each plot are graphical representations of the structured regions resolved in the superimposition, including the stereotypical histone fold domain helices (α1, α2, and α3) and loops (L1 and L2). Other notable helices (H3 αN and H2B αC) are also denoted. Asterisks (*), daggers (†), and double daggers (‡) represent the residues in H3 and H4 which make up the DNA-histone contacts at SHL±0.5, SHL±1.5, and SHL±2.5, respectively.

**Supplemental Figure 4:**
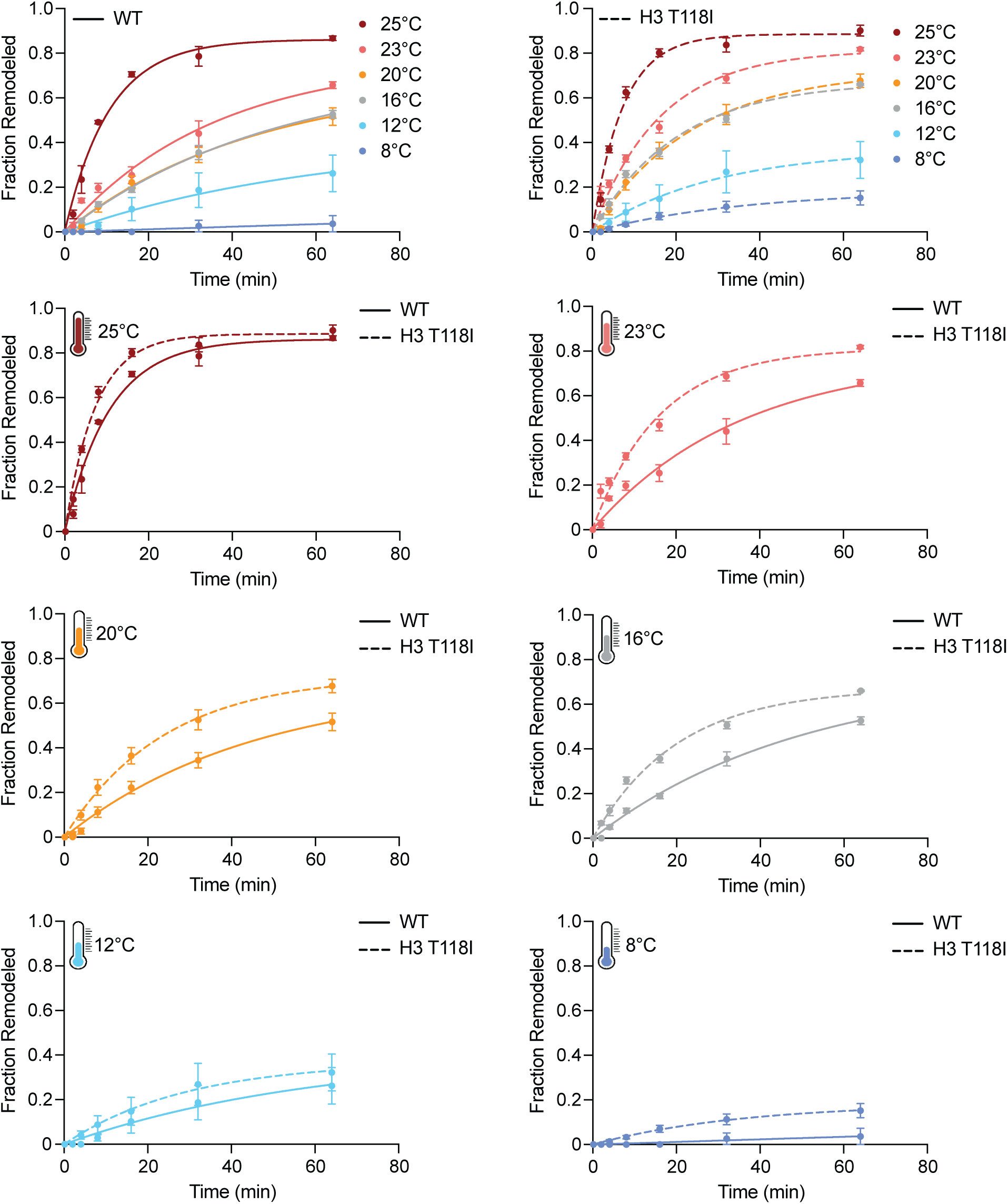
Competitive nucleosome sliding measurements using NURF on WT and H3 T118I nucleosomes from Figure 1 separated by either nucleosome type or individual temperatures. Traces represent the average fraction slid over time from at least three independent replicates. Error is represented in s.e.m.

**Supplemental Figure 5:**
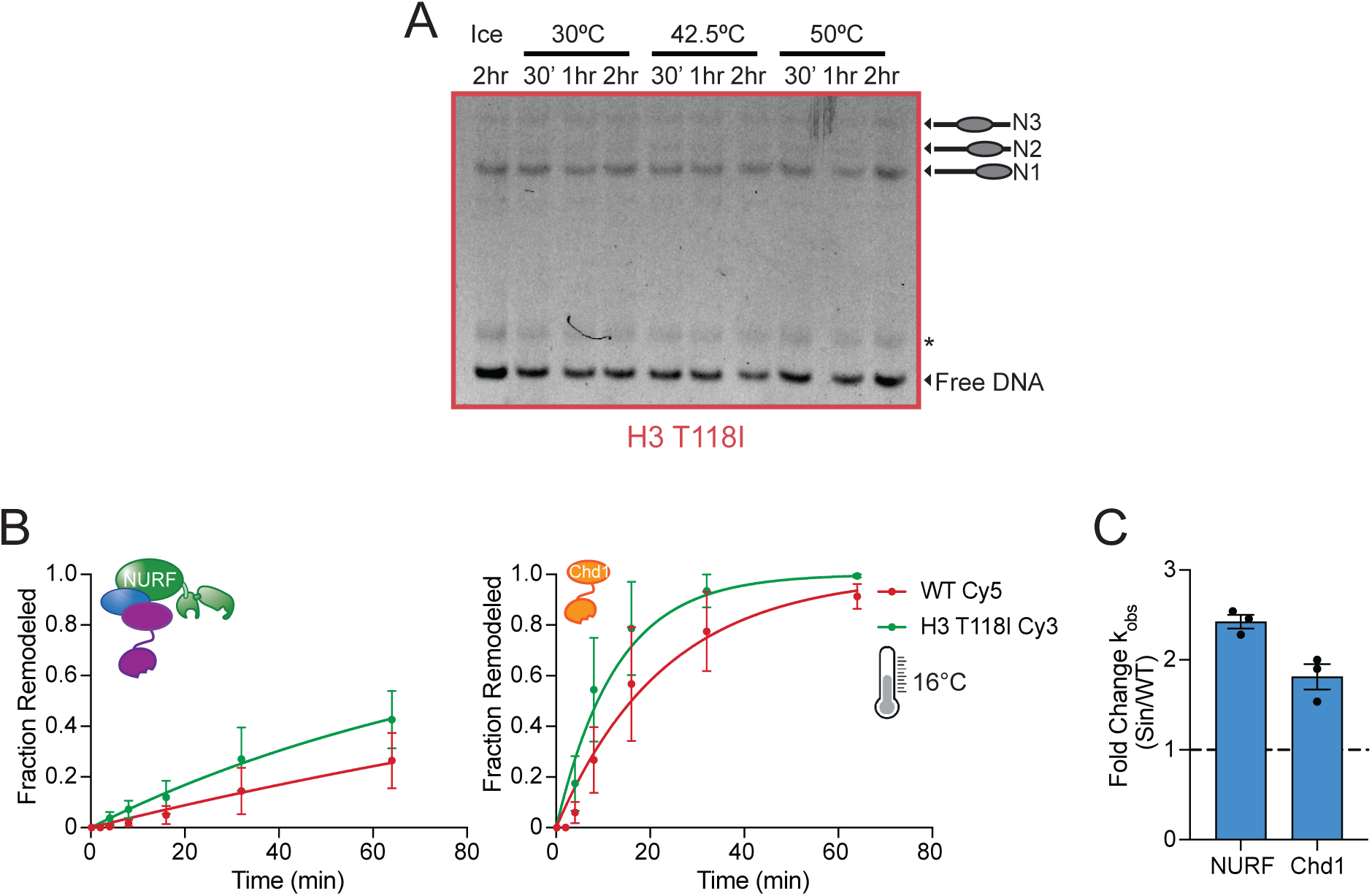
Elevated rates of H3 T118I nucleosome remodeling are not an artifact of thermal mobilization or differential fluorophore effects. (A) Nucleosomes reconstituted on the stronger 601 positioning sequence fail to recapitulate thermal mobility previously observed (51, 52) at elevated temperatures (30, 42.5, and 50°C) on weaker sequences in the absence of enzyme-catalyzed activity. Asterisk depicts a minor, non-specific product from the 601 DNA preparation. (B) Kinetic traces depicting the NURF and Chd1 remodeling of WT (Cy5; red) and H3 T118I (Cy3; green) nucleosomes reconstituted on fluorophores opposite to those in Figure 1 and Figure 4 at 16°C across three independent replicates. Error is reported in s.e.m. (C) Mean fold change comparison of the apparent remodeling rates Sin/WT nucleosomes by NURF and Chd1. A fold change of 1 is depicted by the dashed line.

**Supplemental Figure 6:**
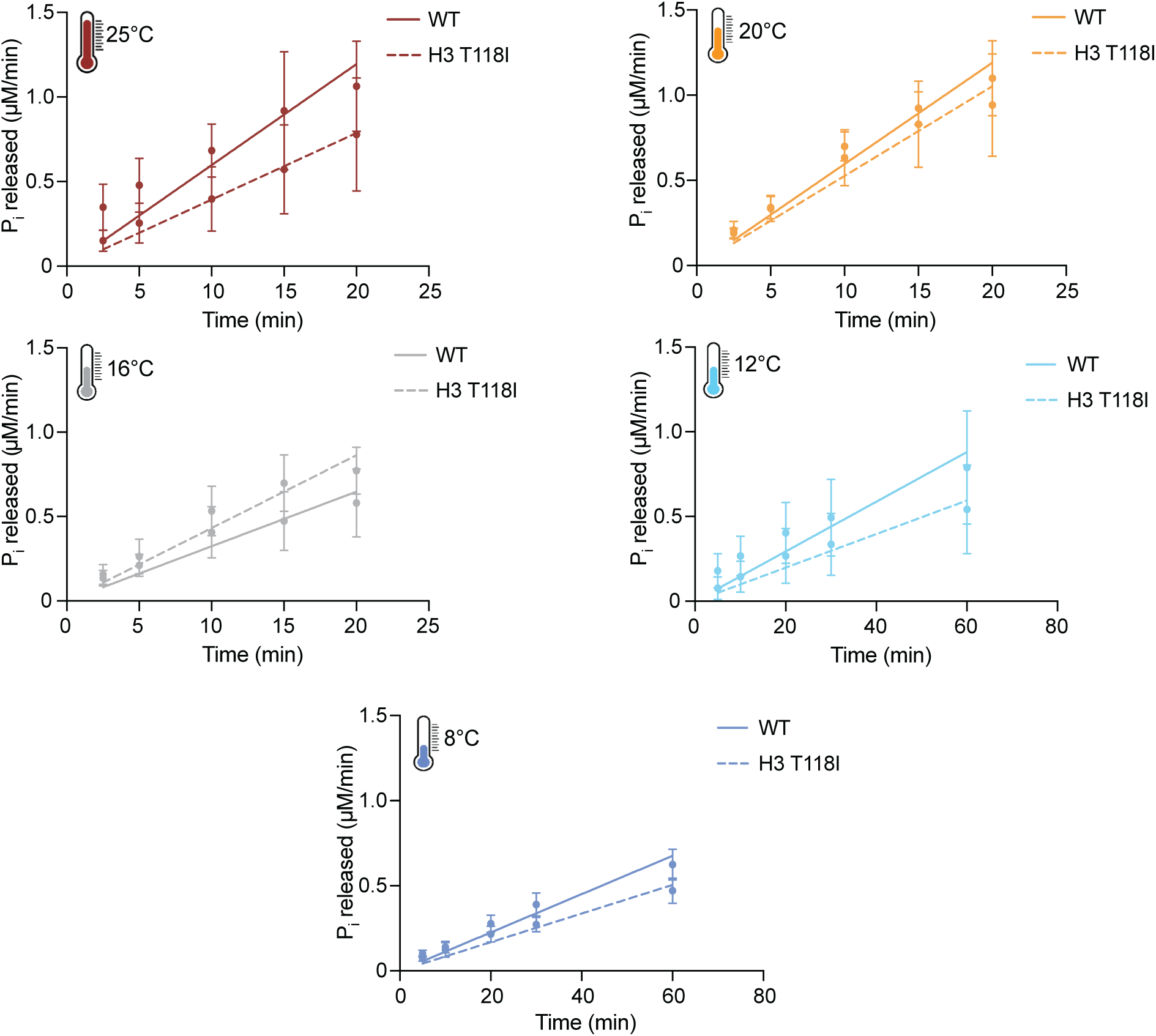
Independent temperature measurements of ATP consumption by NURF over time with WT and H3 T118I nucleosomes from Figure 2. To ensure measurement of initial rate kinetics, measurements were taken within a timescale such that the accumulation of inorganic phosphate (P_i_) is within a linear range. Traces represent the average of three independent replicates and rates are extracted from the slope of the linear regression. Error is represented as s.e.m.

**Supplemental Figure 7:**
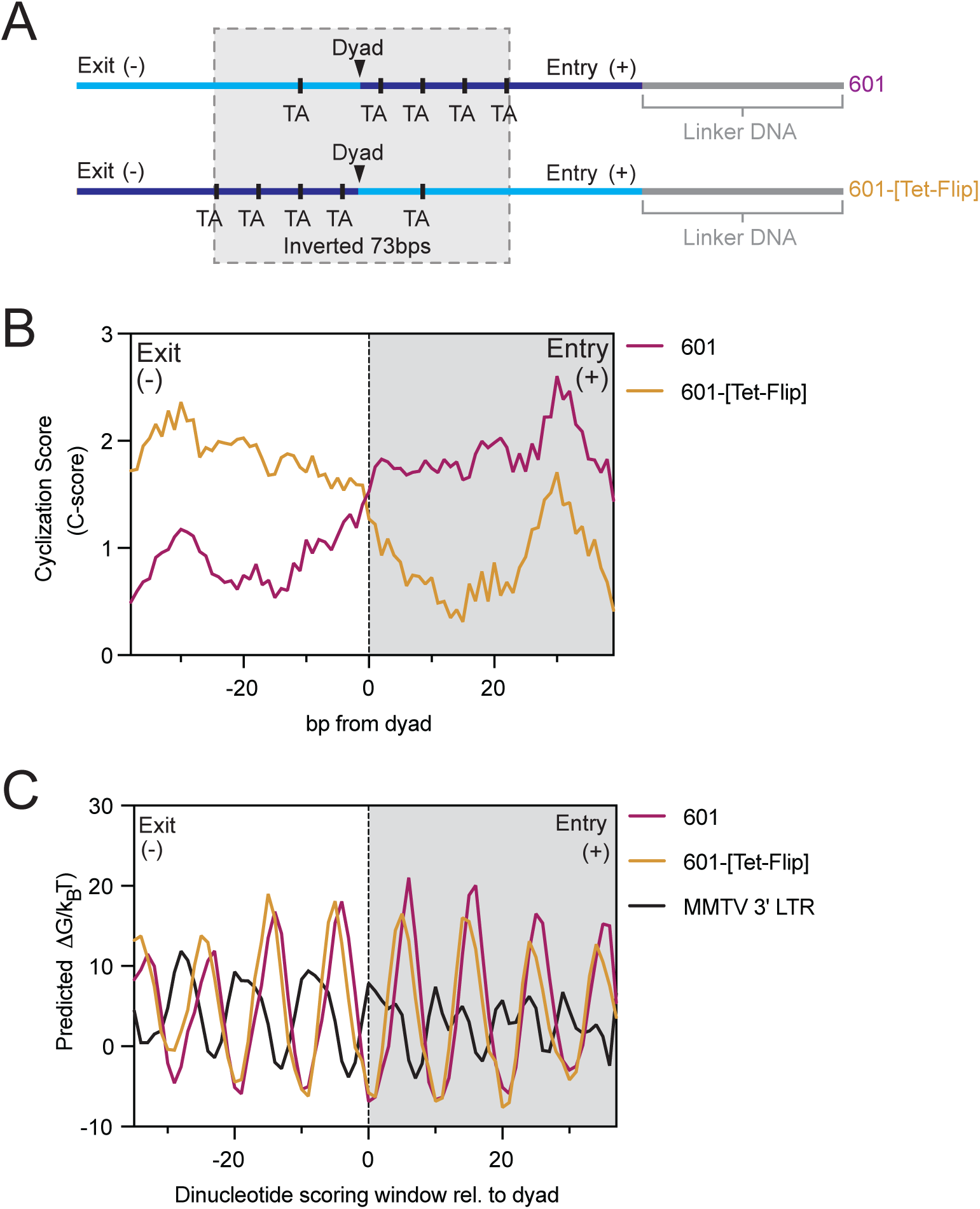
601-[Tet-Flip] is predicted to reciprocally invert intrinsic DNA-sequence flexibilities without global alterations of the energetic landscape. (A) Architecture of the 601 and 601-[Tet-Flip] positioning sequences. The core 147 bp positioning sequences are denoted by either purple or gold, representing the canonical orientation and 601-[Tet-Flip], respectively. 47 bp extranucleosomal DNA at the entry (+) edge of the nucleosome are depicted in black. TA dinucleotide steps are designated by black squares hashmarks within the colored positioning sequence cores. Inverted sequence is denoted by the grey hashed box. (B) DNAcycP2 (99, 100) representation of computationally estimated sequence flexibilities of 601 (maroon) and 601-[Tet-Flip] (gold) sequences centered ±40 bp relative the dyad bp. Gray shading corresponds with the entry (+) half of the nucleosome. (C) Predicted sequence-dependent free-energy landscape of 601, 601-[Tet-Flip], and MMTV 3’ LTR sequences. Predicted energies per position were calculated using previously derived probability model (101). The x-axis denotes the center of the window scanned across each sequence relative to the dyad, with negative and positive positions corresponding with being closer to the exit or entry side, respectively.

**Supplemental Figure 8:**
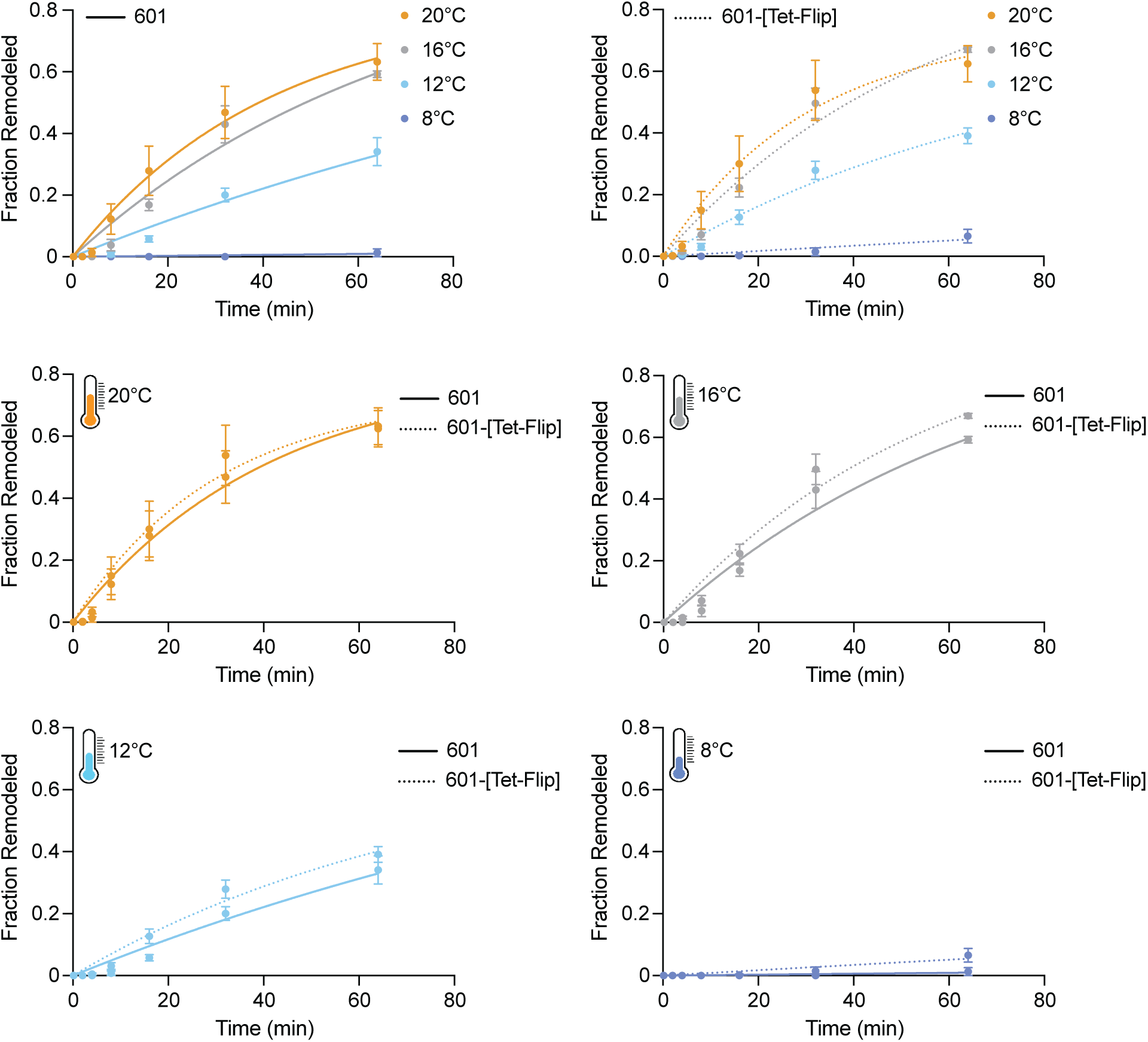
Dual-color nucleosome remodeling measurements of NURF on 601 and 601-[Tet-Flip] nucleosomes from Figure 3 divided by either sequence or individual temperatures. Traces represent the average fraction remodeled over time from at least three independent replicates. Error is represented in s.e.m.

**Supplemental Figure 9:**
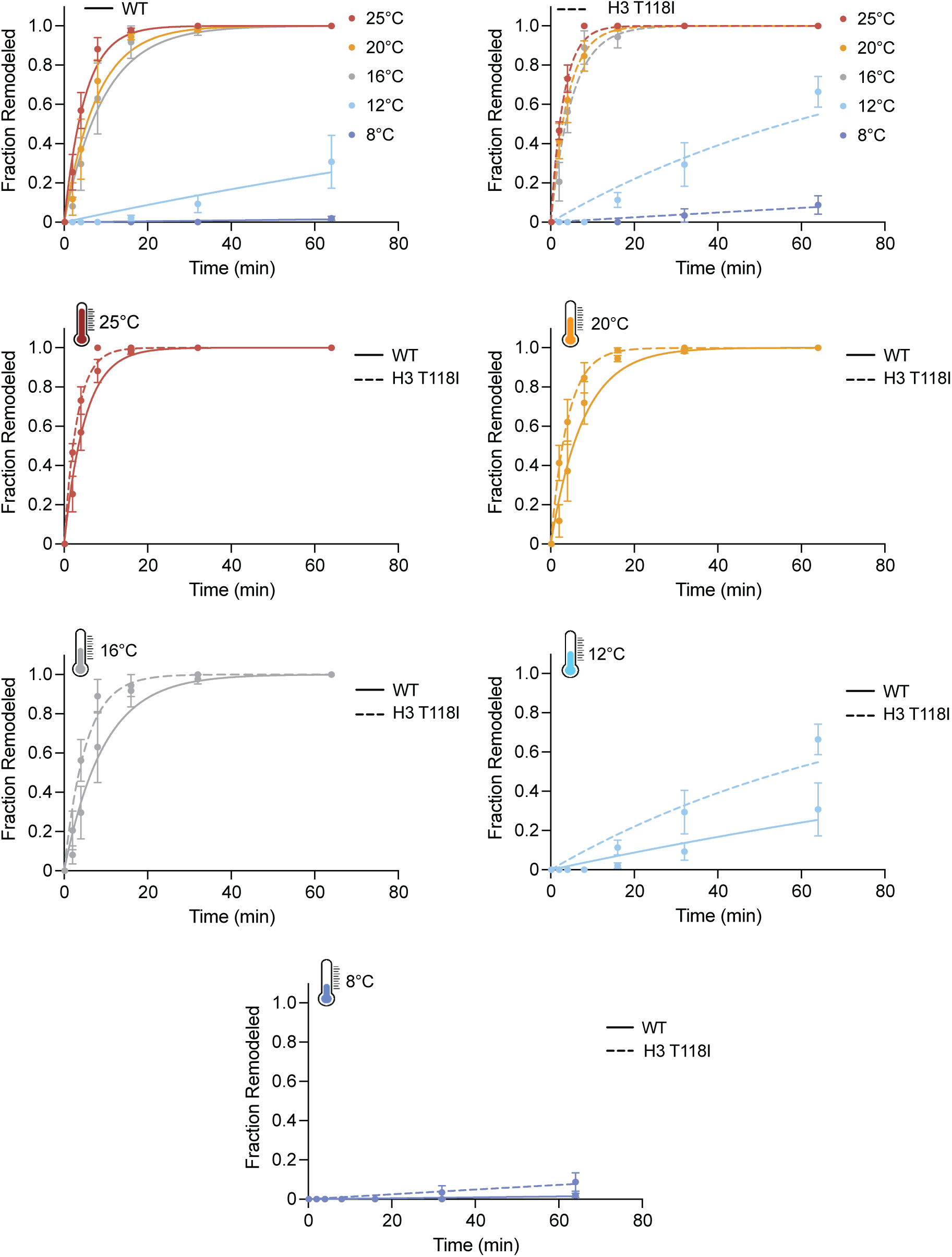
Dual-color nucleosome remodeling measurements using scChd1 on WT and H3 T118I nucleosomes from Figure 4 separated by either nucleosome type or individual temperatures. Kinetic plots represent the mean fraction remodeled over time from three independent experiments. Error is represented in s.e.m.

**Supplemental Figure 10:**
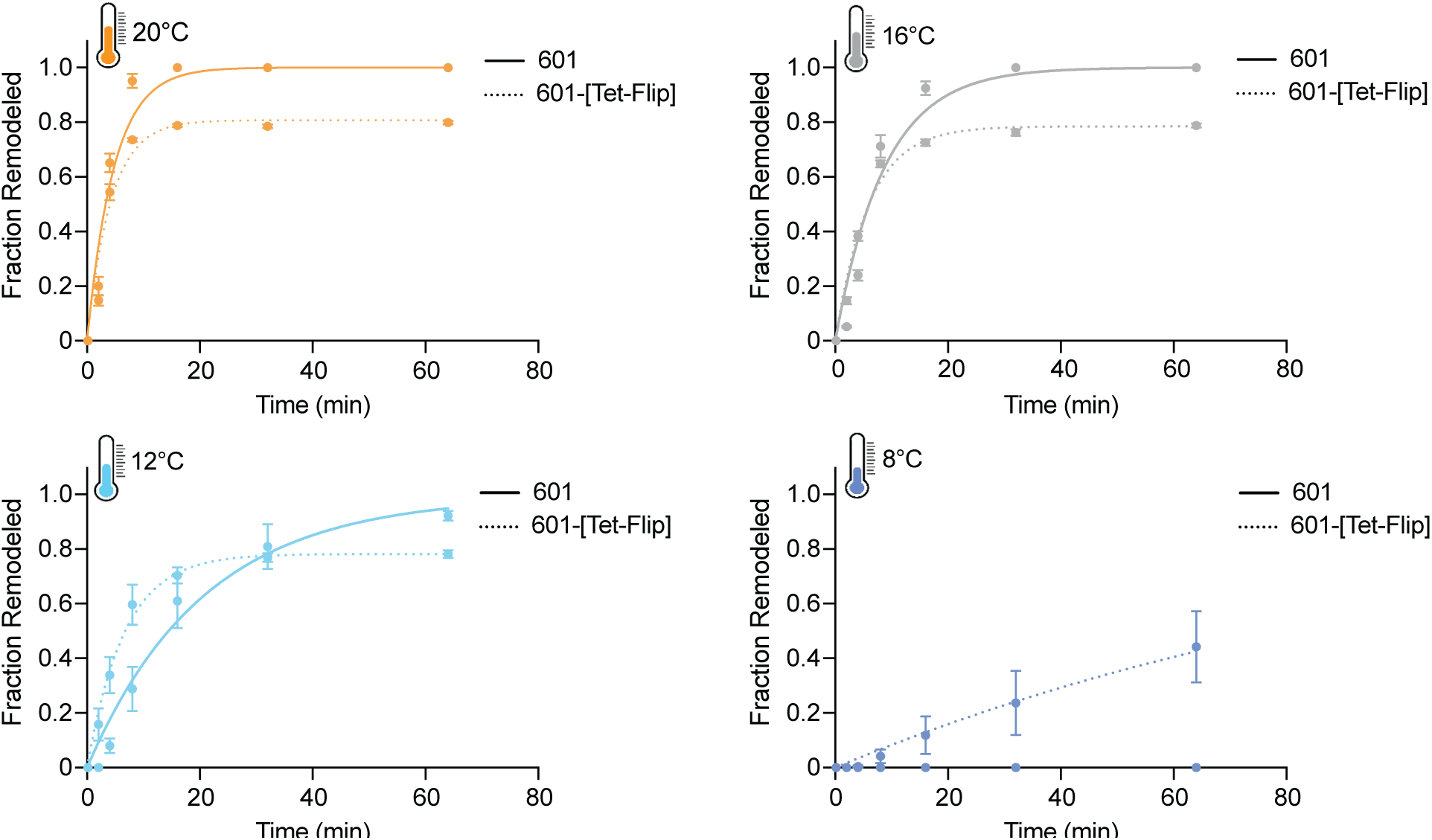
Dual-color nucleosome remodeling measurements using scChd1 on WT nucleosomes reconstituted with either 601 or 601-[Tet-Flip] DNA from Figure 5 separated by individual temperature comparisons. Traces represent the average fraction slid over time from at three independent replicates. Error is represented in s.e.m.

**Supplemental Table 1:**
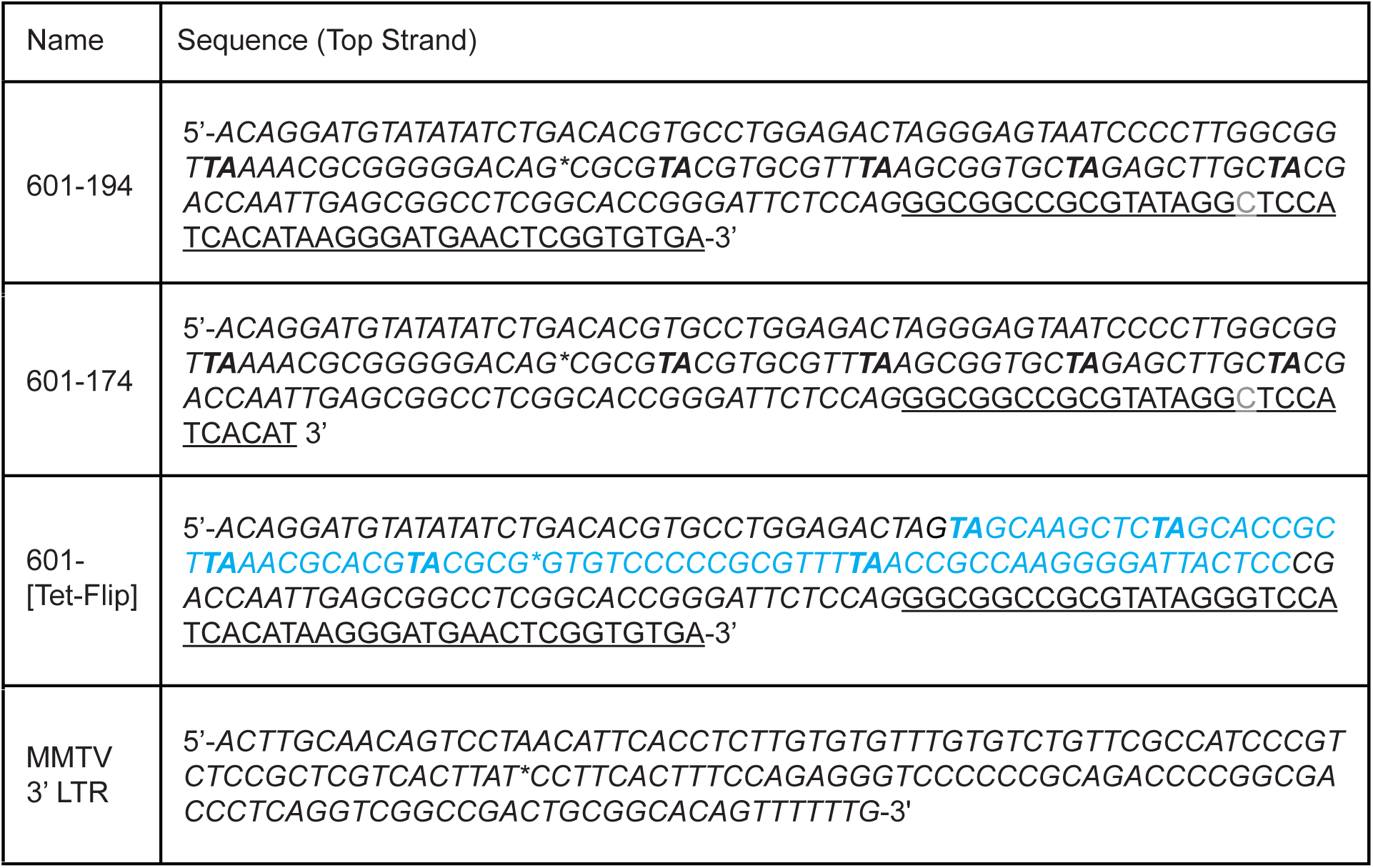
Table of DNA sequences used. The top strand of the duplex is provided. The core 147 bp 601 sequence, and its derivative in 601-[Tet-Flip], are italicized. TA dinucleotide steps are in bold. The inner 73 bp inversion unique to 601-[Tet-Flip] are colored blue. Asterisk denotes the dyad. Linker DNA is underlined. Grey indicates a G-to-C QuikChange product in the parental pGEM-3Z-601 plasmid.

